# Studying Individual Patterns in Attentional Shifts Using Steady-State Visual Evoked Potentials and Their Relations to Mental Health

**DOI:** 10.64898/2026.12.09.772622

**Authors:** Omer Reuveni, Moran Eidelman-Rothman, Andreas Keil, Lior Kritzman, Hadas Okon-Singer, Nava Levit-Binnun

## Abstract

The ability to flexibly focus and shift attention plays a central role in both adaptive and maladaptive psychological functioning. Accordingly, there is a growing need for methods that provide a continuous neural measure of attentional engagement, disengagement, and reengagement at the individual level. In two independent samples (*N* = 69; *N* = 48), we used steady-state visual evoked potentials (ssVEPs) to examine attentional shifts and their relation to mental health measures. Participants viewed two overlapping, neutral stimuli flickering at distinct frequencies and shifted attention between them upon a cue. For each participant, Amplitude Modulation Indices quantified disengagement from the previously attended target and reengagement with the newly cued one. Although the expected cue-driven modulation did not emerge at the group level, participants varied along a continuum, from a target-driven pattern, in which attention shifted as instructed, to a distractor-driven pattern, in which the uncued stimulus elicited the larger response throughout the trial. In Study 1, more target-driven allocation was associated with lower trait anxiety, expressive suppression, and depressive symptoms, and with higher attentional control and trait mindfulness. In Study 2, which used partly different measures, more target-driven allocation was associated with greater acting with awareness and fewer depressive symptoms, and, at trend level, with fewer difficulties in emotion regulation and greater self-compassion, partly replicating the pattern observed in Study 1. These findings highlight ssVEPs as a useful tool for studying individual differences in attentional control and their links to mental health.

## Introduction

Our sensory systems are constantly bombarded with information far exceeding our processing capacities. Attention enables us to navigate this constraint by prioritizing certain inputs over others, thereby shaping perception, working memory, emotional processing, and executive control (Desimone & Duncan, 1995; Luck & Gold, 2008; Okon-Singer et al., 2015; Pessoa et al., 2002). Attentional control, or *the ability to focus and shift attention in a flexible manner*, enables us to engage attention to a relevant stimulus, disengage from it when it is no longer beneficial, and reengage attention to a new more relevant target (Derryberry & Reed, 2002; Luck & Gold, 2008; Petersen & Posner, 2012; Posner et al., 1984). Managing these attentional resources in a flexible way is crucial for maintaining cognitive efficiency in the face of fluctuating demands (Burgoyne & Engle, 2020; Burgoyne et al., 2023; Draheim et al., 2022; Unsworth et al., 2012). More broadly, it supports the capacity to dynamically prioritize what is relevant for perception, action, and adaptive functioning (Vervaeke & Ferraro, 2013; Vervaeke et al., 2012).

Indeed, difficulties in the ability to flexibly focus and shift attention (attentional control) have frequently been associated with maladaptive functioning (McTeague et al., 2016; Shi et al., 2019; Snyder, 2013). For example, anxiety and depression, at both clinical and subclinical levels, are often associated with inefficient allocation of attention, such that information that is irrelevant, distracting, or no longer relevant continues to capture and hold processing resources that should be redirected toward current goals (Berggren & Derakshan, 2014; De Raedt & Koster, 2010; Eysenck et al., 2023; Fuggetta et al., 2025; Hu et al., 2023; Koster et al., 2017; Owens et al., 2012). These inefficiencies are reflected in emotional contexts such as a biased engagement with negative or threatening stimuli, delayed disengagement from irrelevant cues, and reduced reorientation toward new task-relevant targets (Amir et al., 2016; Bar-Haim et al., 2007; Lichtenstein-Vidne et al., 2017; Okon-Singer, 2018; Sanchez et al., 2013; Yaroslavsky et al., 2019). Related effects in neutral tasks suggest that such difficulties may reflect broader limitations in attentional control, rather than only emotion-specific attentional bias (Ansari & Derakshan, 2011; Berggren & Derakshan, 2013; De Lissnyder et al., 2011; Derakshan & Eysenck, 2009; Eysenck et al., 2023; Fuggetta et al., 2025; Owens et al., 2012). Thus, the capacity to engage, disengage, and reengage attention efficiently, while resisting distraction, may be an important attentional marker of individual differences in mental-health-related symptoms.

At the adaptive end of this continuum, more efficient attentional control has been linked to psychological well-being (Dahl et al., 2020). This link is especially evident in mindfulness, which, as both a dispositional trait and a cultivated practice, has been widely associated with well-being (Brown & Ryan, 2003; Goldberg et al., 2022). Mindfulness is commonly conceptualized, in part, as a set of attentional capacities: the ability to allocate and sustain attention on an intended object, to notice and disengage from distractors, and to reengage with the intended focus (Bishop et al., 2004; Lutz et al., 2008; Malinowski, 2013). Consistent with this view, mindfulness-based interventions have been proposed to reduce maladaptive attentional biases, facilitate disengagement from negative or no-longer-relevant stimuli, and strengthen resistance to distractor capture (Garland & Howard, 2013; Holas et al., 2020; Wielgosz et al., 2019). Understood in this way, attentional control is not only a capacity associated with psychological functioning but also a potentially trainable skill (Malinowski, 2013; Tang et al., 2015). Whether expressed as a source of vulnerability or of resilience, its bearing on mental health ultimately turns on how a given individual engages, disengages, and reengages attention among competing demands.

While the endogenous, goal-driven allocation of attention has been studied extensively, examining how it varies across individuals, and how that variation relates to mental health, calls for a method that can read out attentional allocation *directly*, *continuously*, and at the *level of the single participant*. Steady-state visual evoked potentials (ssVEPs) offer such a method (Norcia et al., 2015; Wieser et al., 2016). Because the ssVEP tracks the neural resources allocated to each competing stimulus and can be measured in individual participants, it makes it possible to quantify how a given person engages, disengages, and reengages attention between competing streams, complementing established self-report (Derryberry & Reed, 2002) and behavioral approaches (Burgoyne et al., 2023) with a continuous, individual-level neural index of attentional allocation.

The ssVEP is elicited when a visual stimulus is periodically modulated, for example by flickering at a specific frequency, producing an oscillatory cortical response at the same frequency in visual cortex (Norcia et al., 2015; Vialatte et al., 2010; Wieser et al., 2016). Because the amplitude of this response typically increases when attention is directed toward the flickering stimulus and decreases when attention is withdrawn or suppressed (Adamian & Andersen, 2024; Andersen & Müller, 2010; Keil et al., 2005; Kritzman et al., 2022; Morgan et al., 1996), ssVEP amplitude provides a continuous neural index of stimulus-specific attentional allocation. This continuous readout has been used to characterize the dynamics of attentional facilitation, suppression, disengagement, and reengagement during attentional shifts (Andersen & Müller, 2010; Eidelman-Rothman et al., 2025; Müller et al., 2016; Vieweg & Müller, 2021). Moreover, frequency tagging allows multiple stimuli to be tracked simultaneously by assigning each stimulus a distinct flicker frequency, making it possible to quantify enhancement and suppression of competing inputs even when they are presented concurrently or overlap spatially (Andersen & Müller, 2010; Forschack et al., 2017; Gundlach et al., 2022). A further advantage is the exceptionally high signal-to-noise ratio afforded by narrow-band analysis at the tagged frequencies, which supports reliable estimation of attentional dynamics not only at the group level, but also at the level of individual participants (Eidelman-Rothman et al., 2025; Norcia et al., 2015; Wieser et al., 2016). Importantly, ssVEP-derived individual differences in target enhancement and distractor suppression have been shown to predict behavioral performance on an attentional task (Krishnan et al., 2013) and on a perceptual decision-making task (Nunez et al., 2015), suggesting that these neural indices capture meaningful variability in attentional control.

We recently developed a frequency-tagging paradigm employing this approach to track attentional shifts between competing feature-defined stimuli at both the group and individual levels (Eidelman-Rothman et al., 2025). Briefly, in this paradigm, participants viewed four random dot kinematograms (RDKs) flickering at distinct frequencies, positioned peripherally in overlapping pairs. All RDKs flickered on the screen during the entire trial phase with no changes in stimuli location throughout the trial. Participants were required to covertly engage attention to an initial target (one of the RDKs) and mid-trial were required to disengage from the no-longer-relevant target and reengage with the newly relevant one. This design enabled us to track the full temporal sequence of attentional shifts. At the group level, participants showed the expected dynamic pattern of attentional reallocation following a switch cue. Critically, however, individual-level analyses revealed substantial heterogeneity: some participants showed both disengagement from the previously relevant target and reengagement with the newly relevant target, whereas others showed only one of these processes, or neither. This heterogeneity was not explained by differences in signal-to-noise ratio, suggesting that it reflected meaningful individual differences in attentional control rather than measurement artifacts. These findings underscored the importance of characterizing attentional control at the individual level. At the same time, they left open the question that motivated the present work: whether these individual differences in attentional allocation are psychologically meaningful. That is, whether the way a person deploys attention between competing streams relates to the adaptive and maladaptive dimensions of functioning outlined above, from anxiety, depression, and difficulties in emotion regulation to mindfulness and well-being.

The present studies were designed to address this question. Our central aim was to model individual differences in task performance, to quantify how efficiently each participant allocated attention in accordance with the task goals, enhancing the relevant target and withdrawing from the no-longer-relevant one, and to examine how these differences correspond to dispositional self-report measures. Given the theoretical links between attentional control and psychopathology reviewed above, and the proposed role of attentional control as a mechanism of change in mindfulness-based interventions (Lutz et al., 2015; Lutz et al., 2008; Malinowski, 2013), we hypothesized that more efficient, endogenous target-adherent allocation of attention would be associated with more adaptive psychological functioning, including lower anxiety and depression, greater trait mindfulness and self-reported attentional control, and more adaptive emotion regulation.

To address this question, we conducted two studies that retained the core frequency-tagging logic of Eidelman-Rothman et al. (2025) while simplifying the display to isolate feature-based selection. In both studies, participants covertly attended to one of two spatially overlapping, centrally presented RDKs, shifted attention to the other in mid-trial, and completed self-report measures of mindfulness, attentional control, anxiety, depression, and emotion regulation. Study 2 was designed to replicate Study 1 and to test, using an added divided-attention condition, whether the observed dynamics reflect target-driven reallocation rather than nonspecific expectancy effects tied to the cue and trial structure.

### Study 1

Study 1 was designed to examine whether individual differences in the engagement, disengagement, and reengagement of attention between competing stimuli are psychologically meaningful, that is, whether they relate to dispositional measures of psychological functioning. The paradigm retained the core frequency-tagging logic of our previous study while introducing methodological refinements: participants viewed two spatially overlapping RDKs, one red and one green, presented centrally, rather than four RDKs presented in overlapping pairs to the left and right of fixation. This enabled a simplified design that reduced spatial confounds and concerns about eye-movement artifacts and allowed us to isolate feature-based attentional allocation. As before, participants engaged attention to one of the two RDKs, disengaged from it following a switch cue, and reengaged with the newly relevant one, while ssVEP amplitude provided a continuous readout of the attentional resources allocated to each stimulus.

Following the proposed link between attentional control and adaptive functioning (McTeague et al., 2016; Shi et al., 2019), and the dynamics observed in Eidelman-Rothman et al. (2025), we made three predictions. First, at the group level, ssVEP amplitude should increase for the cued target and decrease for the uncued one, with this pattern reversing after the target switch. Second, participants should differ in how closely their ssVEP time course follows this cue-driven pattern, and the paradigm should be able to resolve that variation at the level of the individual. Third, closer correspondence to the cue-driven pattern should be associated with more adaptive psychological functioning: higher trait mindfulness and self-reported attentional control, lower trait anxiety and depressive symptoms, greater use of cognitive reappraisal, and less use of expressive suppression.

## Method

### Participants

Seventy-eight participants with normal or corrected-to-normal vision and no color blindness were recruited from the university’s psychology department in exchange for course credit. Exclusion criteria included any current or past neurological disorder. Nine participants were excluded prior to the main analyses: two for equipment malfunction, three because their behavioral data were missing and their accuracy score could not be calculated (see Behavioral Accuracy), one for excessively noisy EEG, and three on the basis of ssVEP signal quality (see Signal-to-Noise Ratio Analysis). This yielded a final sample of 69 participants for the ssVEP analyses. Three of these did not complete the self-report battery, giving *N* = 66 for all brain–behavior analyses (44 women and 22 men; aged 18–28 years, *M* = 21.79, *SD* = 1.93). The study was approved by the Institutional Review Board of Reichman University, and all participants provided written informed consent prior to participation.

### Experimental Stimuli

Two overlapping random dot kinematograms (RDKs) of different colors (red, RGB = 1, 0, 0, and green, RGB = 0, 0.8, 0) were presented centrally on the screen. Each RDK consisted of a population of 300 dots flickering at either 15 or 17.5 Hz, with the assignment of stimulation frequency to color counterbalanced pseudo-randomly across participants. The outer edges of each circle-shaped RDK had a visual angle of 10.7 degrees. Each dot in the RDK occupied 0.22 degrees of visual angle and was moving randomly to one of four cardinal directions. To sustain task engagement, a behavioral task was designed in which coherent-motion events (333-ms intervals during which 80% of the dots in the attended RDK moved in a common direction) were embedded in the display (see Experimental Task). Stimuli were presented against a black background on a 24-inch monitor display (AOC G2460PF), with resolution of 1920 × 1080, and a refresh rate of 60 frames per second.

### Experimental Task

Each trial started with the presentation of a red or green fixation cross located at the center of the screen (Figure 1), indicating one of the two possible attentional targets: a green cross instructed participants to attend to the green RDK, and a red cross instructed attention to the red RDK. Targets occurred with equal probability. The cue cross was displayed for a random interval of 1–2 s (mean: 1.5 s ± 0.5 s jitter), after which both RDKs appeared simultaneously on screen. A target shift occurred in the middle of the trial: after a random interval of 2.5 to 3.5 s (average of 3 s across trials ± 0.5 s jitter, to avoid temporal expectancy effects) the fixation cross changed its color (“target switch”), cueing participants to disengage from the currently attended RDK and redirect attention to the other RDK. Both RDKs remained on the screen until a 6 s interval elapsed. Each trial thus comprised two successive attentional phases: initial engagement with the first target followed by a switch-mandated shift to the second. In addition, to ensure sustained task engagement, participants were asked to detect short intervals of coherent motions in the attended stimulus, which occurred in 30% of the trials. Coherent motion events could appear in the first attended target (before the condition switch), in the second attended target (after the switch), or in both, and their onset did not occur earlier than 0.4 s following the onset of the RDKs or the target switch and not later than 0.25 s before the switch or the end of the trial. At the end of each trial, participants were asked to report the number of coherent motions they detected using a button press (possible answers were 0, 1, or 2 coherent motions). The experiment included a total of 60 trials, presented in 2 blocks of 30 trials with one break between the blocks. Participants were instructed to maintain their gaze on the fixation cross during the entire task.

**Figure 1.**
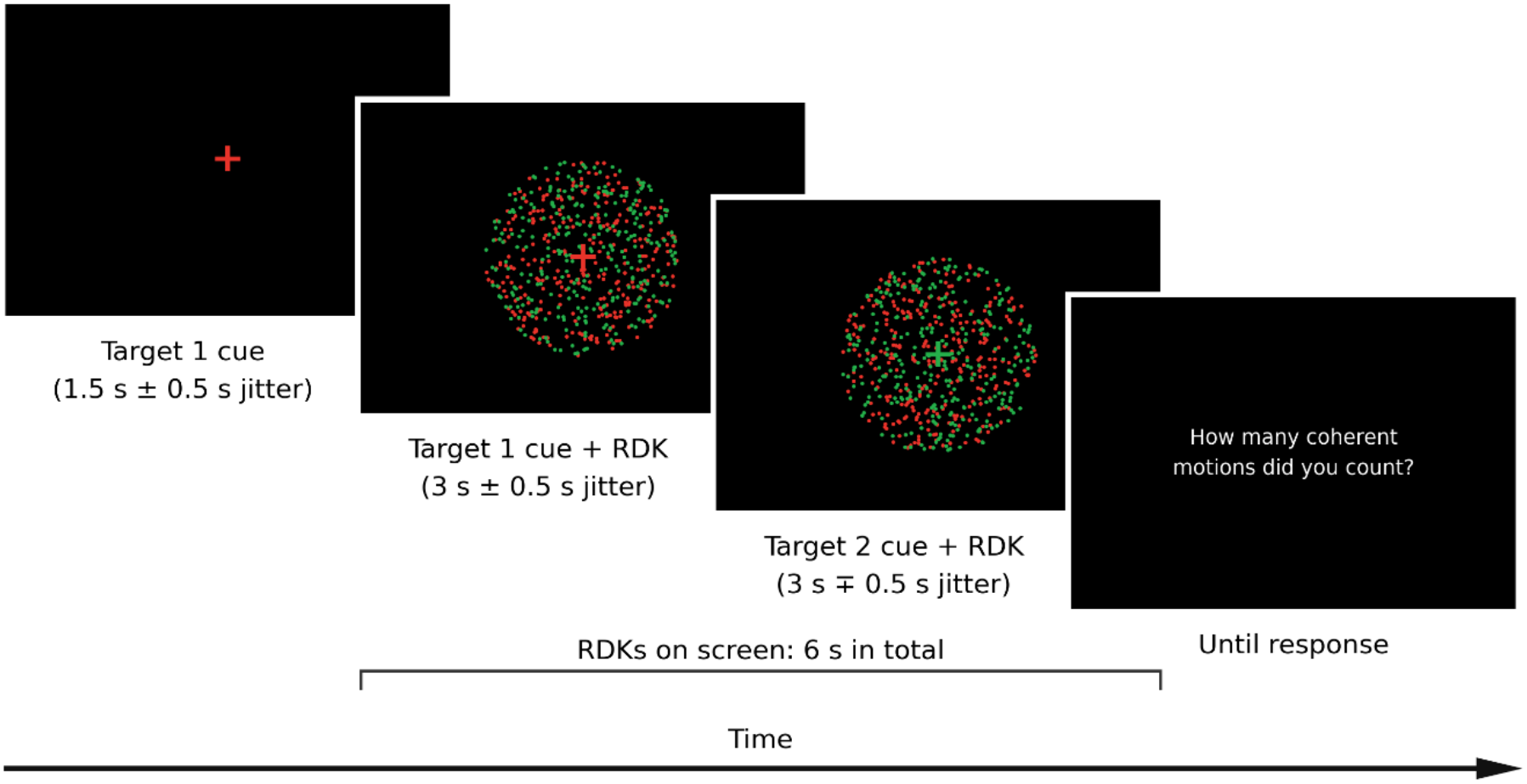
The experimental trial design and configuration (not to scale). Each trial started with 1.5 s ± 0.5 s presentation of a red or green fixation cross located at the center of the screen, followed by the appearance of two RDKs (two clouds of dots, each flickering in one of the stimulation frequencies). After a random interval of 2.5 to 3.5 s the fixation cross changed its color (“target switch”), and all flickering dots remained on the screen until a 6 s interval elapsed. Participants had to direct their attention to the target according to the fixation cross. At the end of each trial participants were asked to report the number of coherent motions they counted (0, 1, or 2).

### Procedure

Upon arrival at the lab, participants were given an overview of the experiment, and after signing a consent form, they were connected to the EEG setup. The experiment took place in a dimly lit room. Participants were seated approximately 0.65 meters from the screen. Following a 6-minute baseline recording (3 minutes of resting state with eyes open and 3 minutes with eyes closed) they were provided with instructions for the main task and performed a training session of at least 18 trials, until the experimenter confirmed that participants understood the task (via conversation and observation of their performance during the practice trials). They then performed the main task followed by an additional resting state recording performed identically to the resting state prior to the experimental task. Following EEG data acquisition participants filled in the self-report questionnaires (see Self-Report Measures).

### Data Acquisition

Continuous electroencephalographic (EEG) activity was recorded using the ActiveTwo BioSemi system (BioSemi, Amsterdam, The Netherlands). Recordings were obtained from 64 scalp electrodes based on the ten-twenty system, as well as from two electrodes placed on the left and right mastoids. The electrooculogram (EOG) generated from blinks and eye movements was recorded from four facial electrodes: two approximately 1 cm above and below the participant’s right eye, one approximately 1 cm to the left of the left eye, and one approximately 1 cm to the right of the right eye. The common ground during acquisition was formed by the Common Mode Sense active electrode and the Driven Right Leg passive electrode, as per BioSemi’s design. All bioelectric signals were digitized at 2048 Hz using ActiView software (BioSemi), with an online high-pass filter at 0.16 Hz and a low-pass filter at 100 Hz. Electrode offsets were maintained within ±25 mV. To achieve precise synchronization between visual stimulus onset and EEG event markers, photodiodes affixed to the monitor were used to register stimulus events with high temporal accuracy (Peterson et al., 2014).

### Data Preprocessing

Offline preprocessing was performed in MATLAB (The MathWorks; R2025a), using in-house built scripts, based on functions from EEGLAB (Delorme & Makeig, 2004) and FieldTrip (Oostenveld et al., 2011). The continuous data were band-pass filtered offline in the 1–60 Hz range (Hamming-windowed sinc finite impulse response [FIR] filter) and then down-sampled to 512 Hz. Subsequently, the data were segmented into 8 s epochs from 1 s before the onset of the RDKs to 1 s after the offset of the RDKs. The data were then re-referenced to the average of both mastoids. Eye movement and blink artifacts were identified and corrected using the Second Order Blind Identification method (SOBI; Belouchrani et al., 1997) and the ICLabel plugin (Pion-Tonachini et al., 2019). Independent components receiving an eye-artifact classification probability exceeding 0.9 were removed. In order to ensure that only endogenous attentional shifts were employed without contamination from exogenous attentional cues, trials containing coherent motions (that served for verifying task-engagement) were excluded from the analysis. Noisy electrodes were identified and spherically interpolated followed by artifactual trials identified and rejected using the Statistical Control of Artifacts in Dense Arrays Studies (SCADS) procedure (Junghöfer et al., 2000). Questionnaire data, stored in SPSS (.sav) format, were read and merged with the EEG-derived measures by participant ID in R (version 4.4.1; R Core Team, 2024) using the haven package (Wickham et al., 2023).

### ssVEP Analysis

The analysis largely followed the steps described in Eidelman-Rothman et al. (2025). In brief:

### ssVEP Signal Quality Evaluation

To visualize and evaluate the quality of the ssVEP signal prior to the main analysis, the preprocessed time-domain EEG data were averaged across trials, posterior electrodes (O1, Oz, POz, O2), conditions, and participants. The frequency content of the data was estimated by subjecting the trial-averaged time domain data to a Fast Fourier Transform (FFT) analysis. Reliable peaks at 15 and 17.5 Hz confirmed robust steady-state responses at the stimulation frequencies prior to further analysis.

### Rhythmic Entrainment Source Separation (RESS) Analysis

The ssVEP responses were extracted via rhythmic entrainment source separation (RESS; Cohen & Gulbinaite, 2017), a data-driven spatial filtering approach that maximizes the signal-to-noise ratio at a target frequency across all scalp electrodes without relying on a priori electrode selection. For each participant, a joint spatial filter capturing both stimulation frequencies was constructed by filtering the EEG data at each target frequency and at ±1 Hz flanking frequencies for noise estimation. The resulting signal and noise filtered matrices were averaged across the two target frequencies prior to covariance computation, yielding a single pooled signal covariance matrix and a single pooled reference (noise) covariance matrix. Signal covariance was computed from data narrow-band filtered at each target frequency using a Gaussian filter (0.2 Hz full width at half maximum [FWHM]), and reference covariance from data filtered at ±1 Hz around it (1 Hz FWHM). The spatial filter was constructed from all trials pooled, over a window extending from 1 s after RDK onset to 1 s before RDK offset (2048 samples), thereby excluding onset and offset transients. A generalized eigen-decomposition of these two matrices was then performed, and the eigenvector associated with the largest eigenvalue was selected as the optimal spatial filter and applied to the broadband EEG to produce a single RESS time series per trial. Interpolated electrodes were excluded from the covariance matrix computation (Cohen & Gulbinaite, 2017).

### ssVEP Amplitude Extraction and the Amplitude Modulation Indices

To quantify the deployment of attention around the target switch, trials were sorted into the two attentional conditions defined in Eidelman-Rothman et al. (2025). For each stimulation frequency, we extracted the full length of all trials in which this frequency was the attended target before the switch (i.e., target 1). Similarly, for each stimulation frequency, trials in which this frequency was the attended target after the switch (i.e., target 2) were extracted. Thus, two attentional conditions were formed: (i) “engage target 1 – disengage target 1” and (ii) “ignore target 2 – reengage target 2”. For each participant and each stimulation frequency (15 and 17.5 Hz), the single-trial RESS time series were averaged across trials within each condition to yield a single evoked time series per condition and frequency. The ssVEP amplitude was then extracted within two non-overlapping temporal windows defined relative to RDK onset: a pre-switch window (0.5–2.5 s) and a post-switch window (3.5–5.5 s). Given that the target switch occurred on average three seconds after RDK onset with a ±0.5 s jitter, both windows were offset by 0.5 s from the mean switch and excluded the 2.5–3.5 s jitter interval, ensuring that each window captured a single, stable attentional phase uncontaminated by the switch-related transient. Each 2 s window (1024 samples) was linearly detrended prior to spectral analysis, removing its mean and linear trend so that residual low-frequency drift surviving the 1–60 Hz band-pass could not leak into adjacent bins. Spectral amplitude at the stimulation frequency was then obtained via FFT and taken from the single frequency bin; with 1024-sample windows, 15 and 17.5 Hz correspond exactly to frequency bins (Keil et al., 2022). This procedure yielded four amplitude values per frequency: the engaged response to the first target before the switch (A_engage_), its disengaged response after the switch (A_disengage_), the ignored response to the second target before the switch (A_ignore_), and its reengaged response after the switch (A_reengage_).

From these amplitudes, two Amplitude Modulation Indices (AMIs; Müller et al., 2016) were computed per stimulation frequency to quantify the two component processes of the attentional shift. The disengagement AMI (AMI_disengagement_), computed within the first attentional condition (Equation 1), indexes the relative reduction in the response to the first target once it was no longer to be attended, such that positive values reflect successful disengagement. The reengagement AMI (AMI_reengagement_), computed within the second attentional condition (Equation 2), indexes the relative enhancement of the response to the second target once it became the attended target, such that positive values reflect successful reengagement. Both indices are bounded between −1 and 1; a value above zero reflects amplitude modulation in the direction prescribed by the cue, a value near zero reflects an absence of modulation, and a negative value reflects modulation opposite to the instructed shift. Each index was computed separately for the two stimulation frequencies and averaged across frequencies to yield a single AMI_disengagement_ and a single AMI_reengagement_ per participant. Because both indices contrast amplitudes measured at two different time points, they are sensitive to any attention-independent change in response magnitude across the trial, such as the onset build-up of the steady-state response. We therefore verified that the reported associations were unchanged when this component was removed (Supplementary Section S1).

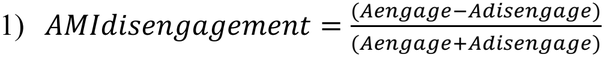

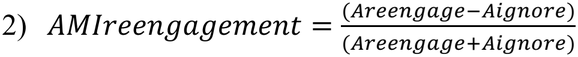

### Time-Varying ssVEP Amplitude

To visualize the temporal dynamics underlying the two indices, a time-resolved estimate of tagged amplitude was additionally computed. Single-trial RESS series were linearly detrended over the RDK period and averaged within each attentional condition; the condition-averaged waveform was band-pass filtered around each stimulation frequency (zero-phase Butterworth, order 13, tag ± 0.5 Hz) and Hilbert-transformed to obtain the instantaneous amplitude envelope (Keil et al., 2022), ℎ*_c_*_,*f*_(*t*), of attentional condition *c* at stimulation frequency *f*. To place the two stimulation frequencies on a common scale despite the 1/f decrease of amplitude with frequency, each frequency’s envelope was expressed as percentage change from a single reference scalar, *B_f_*, defined as the mean across the RDK period (0–6 s) of the average of the two attentional conditions’ envelopes at that frequency:

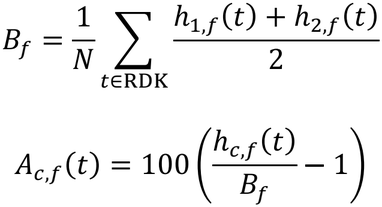

where *N* is the number of samples in the RDK period. Because *B_f_* is a single constant shared by both attentional conditions and by both analysis windows, this rescales the two frequencies without altering the shape of either condition’s time course or of the difference between them. The two normalized envelopes were then averaged across stimulation frequencies to yield one trajectory per attentional condition.

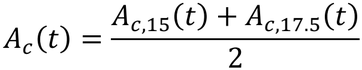

This trajectory was then smoothed with a 0.78 s moving mean for display in figures only. These trajectories are presented for illustration only; all values reported in the main text derive from the windowed FFT amplitudes described above. As a convergent check, both modulation indices were additionally derived from the (unnormalized) envelopes rather than from the frequency spectrum; this is reported in Supplementary Section S2 and yields a closely matching pattern of associations.

### Behavioral Accuracy

Behavioral accuracy scores in the coherent motion detection task were calculated using the following equation which was based on Pollatos and Schandry (2004).

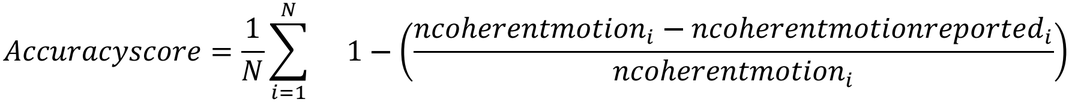

Where *N* is the total number of trials in which coherent motions were presented and *n* is the number of coherent motions in a specific trial (*i*). Only trials including coherent motion events were used for accuracy calculation.

### Self-Report Measures

Following completion of the EEG task, participants completed a battery of self-report questionnaires assessing psychological constructs relevant to attentional control and mental health.

**Mindful attention and awareness** were evaluated using the Mindful Attention Awareness Scale (MAAS; Brown & Ryan, 2003), a 15-item questionnaire on which participants rate how often they experience lapses of attention and awareness in daily life (e.g., “I find it difficult to stay focused on what’s happening in the present”), on a 6-point scale (1 = Almost always to 6 = Almost never), with higher scores reflecting greater dispositional mindfulness (Cronbach’s α = .86).

**Attentional control** was assessed with the Attentional Control Scale (ACS; Derryberry & Reed, 2002), a 20-item measure of the capacity to concentrate, shift attention, and suppress intrusive thoughts (e.g., “When I need to concentrate and solve a problem, I have trouble focusing my attention”), rated on a 4-point scale (1 = Almost never to 4 = Always), with higher scores indicating better attentional control (α = .85).

**Trait anxiety** was measured using the trait subscale of the State-Trait Anxiety Inventory (STAI; Spielberger et al., 1970), a 20-item measure of stable individual differences in anxiety proneness (e.g., “I worry too much over something that really doesn’t matter”), rated on a 4-point scale (1 = Almost never to 4 = Almost always), with higher scores indicating greater trait anxiety (α = .90).

**Depressive symptoms** were assessed with the Patient Health Questionnaire-9 (PHQ-9; Kroenke et al., 2001), a 9-item measure of how often each symptom of depression was experienced over the preceding two weeks (e.g., “Little interest or pleasure in doing things”), rated on a 4-point scale (0 = Not at all to 3 = Nearly every day), with higher scores indicating more severe depressive symptoms (α = .72).

**Emotion regulation strategies** were evaluated with the Emotion Regulation Questionnaire (ERQ; Gross & John, 2003), which assesses the habitual use of cognitive reappraisal (6 items; e.g., “When I want to feel more positive emotion (such as joy or amusement), I change what I’m thinking about”; α = .68) and expressive suppression (4 items; e.g., “I keep my emotions to myself”; α = .70), rated on a 7-point scale (1 = Strongly disagree to 7 = Strongly agree), with higher scores indicating more frequent use of each strategy.

### Statistical Analysis

Group-level evidence for attentional disengagement and reengagement was assessed by testing AMI_disengagement_ and AMI_reengagement_ against zero using two-tailed one-sample *t*-tests as in Müller et al. (2016); an index significantly greater than zero indicates that the corresponding process was, on average, expressed across the sample. To characterize individual differences in attentional deployment, the distributions of AMI_disengagement_ and AMI_reengagement_ were examined across participants. Bivariate Pearson correlations were computed between each modulation index and the self-report measures, with Spearman rank correlations reported alongside to confirm associations were not carried by extreme values. False discovery rate (FDR) correction (Benjamini & Hochberg, 1995) was applied separately within each modulation index. Full correlation tables, uncorrected and corrected, for both indices and both quantifications, are provided in Supplementary Section S3.

### Signal-to-Noise Ratio (SNR) Analysis

To ensure that individual differences in attentional profiles were not attributable to individual variations in ssVEP signal quality, SNR values were calculated for each participant. SNR was computed by extracting the power at each stimulation frequency (15 and 17.5 Hz; i.e., the signal) and dividing it by the average power of neighboring frequencies (±0.5–1.25 Hz; i.e., the noise). Power values were extracted from the RESS time series described in the “Rhythmic Entrainment Source Separation (RESS) Analysis” section above. SNR values were z-scored across the sample separately for each stimulation frequency, and participants whose SNR fell more than two standard deviations below the sample mean at either frequency were excluded (*n* = 3), yielding a final sample of 69. Subsequently, the relationship between individual SNR scores and AMIs was examined to confirm that individual differences in attentional profiles were not driven by differences in signal quality.

### Control for Alpha-Band Contamination

Tagged responses could in principle be inflated by alpha-band activity (Gulbinaite et al., 2019; Keitel et al., 2019), via two routes with opposing predictions: direct spectral leakage from the alpha band (8–12 Hz), which should affect 15 Hz more than 17.5 Hz because it lies closer to the band, or contamination by alpha’s second harmonic, which should affect 17.5 Hz (2 × 8.75 Hz) more than 15 Hz. Alpha power (8–12 Hz) was extracted per trial from a posterior cluster (O1, Oz, POz, O2, excluding interpolated electrodes) in a pre-RDK fixation baseline and in the two analysis windows, and correlated with ssVEP amplitude and with each modulation index. The frequency asymmetry was tested with Williams’s *t* for dependent overlapping correlations (Steiger, 1980; Williams, 1959), using a single alpha summary (the mean of the three windows). Full results are reported in Supplementary Section S4.

## Results

### Behavioral Accuracy

Participants were successful at performing the visual task, as indicated by their high behavioral accuracy scores (*M* = 0.97, *SD* = 0.05, range: 0.69–1); no participant fell below the predefined threshold of 0.60.

### ssVEP Signal Quality Analysis

The steady-state visual evoked signal is illustrated in Figure 2a. Reliable peaks at the stimulation frequencies (15 and 17.5 Hz) are clearly seen in the FFT amplitude spectrum (Figure 2b). Figure 2c shows the topography of activity in each stimulation frequency.

**Figure 2.**
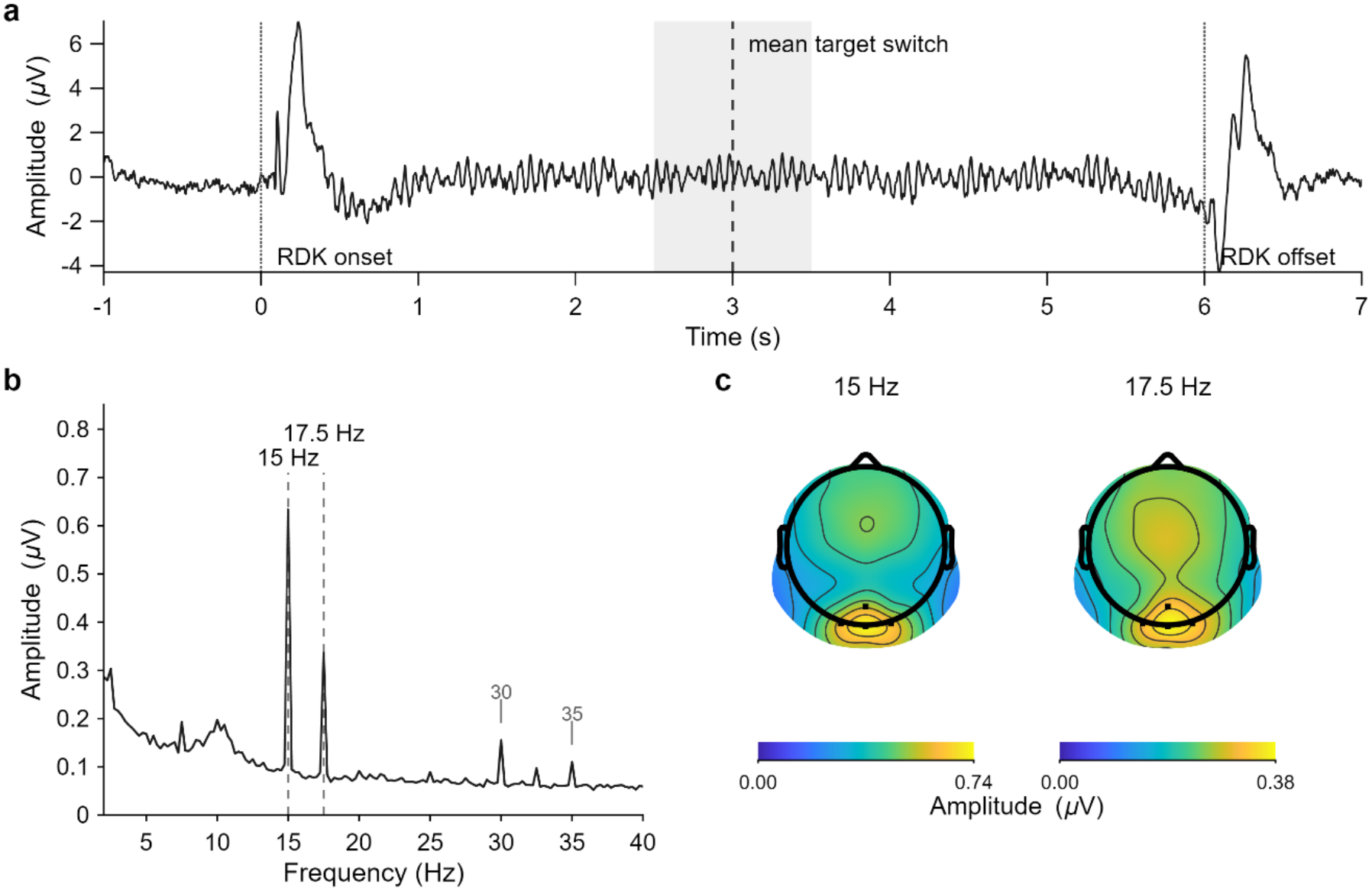
Illustration of the steady-state visual evoked signal. (a) Grand-average time-domain waveform from posterior electrodes (O1, Oz, POz, O2), averaged across trials, attentional conditions, and participants. Dotted lines mark RDK onset and offset; the dashed line marks the mean target switch (3 s) and the shaded band the 2.5–3.5 s interval over which it was jittered. (b) Amplitude spectrum of the trial-averaged data from the same electrodes. Distinct peaks are evident at both stimulation frequencies (15 and 17.5 Hz; dashed lines), together with their second harmonics (30 and 35 Hz). (c) Scalp topographies of response amplitude at each stimulation frequency, averaged across trials, conditions, and participants. Each map is scaled to its own range (shown beneath it).

### Group-Level ssVEP Dynamics

At the group level neither index showed the predicted cue-consistent modulation. AMI_disengagement_ was significantly below zero (*M* = −0.034, *SD* = 0.091, *t*(68) = −3.08, *p* = .003); however, this reflects the attention-independent build-up of the steady-state response across the trial rather than reversed attentional modulation, as it was abolished once the build-up was removed (*M* = −0.011, *t*(68) = −1.04, *p* = .303; Supplementary Section S1). AMI_reengagement_ did not differ from zero (*M* = +0.014, *SD* = 0.099, *t*(68) = 1.20, *p* = .234). In line with our second prediction, closer inspection revealed substantial inter-individual differences despite reliable single-subject responses; these individual differences in attentional allocation were then examined directly.

### Individual Attentional Profiles

Analysis at the single-subject level revealed that AMI_disengagement_ and AMI_reengagement_ varied widely across participants (Figure 3). AMI_disengagement_ scores ranged from −0.287 to +0.186 (*M* = −0.034, *SD* = 0.091) and AMI_reengagement_ scores from −0.222 to +0.351 (*M* = 0.014, *SD* = 0.099), each centered near zero with substantial dispersion. This spread confirms pronounced inter-individual variability in how attentional resources were deployed in response to the task cues (see Figure 4 for single-participant examples) and motivates the individual-differences analyses reported below.

**Figure 3.**
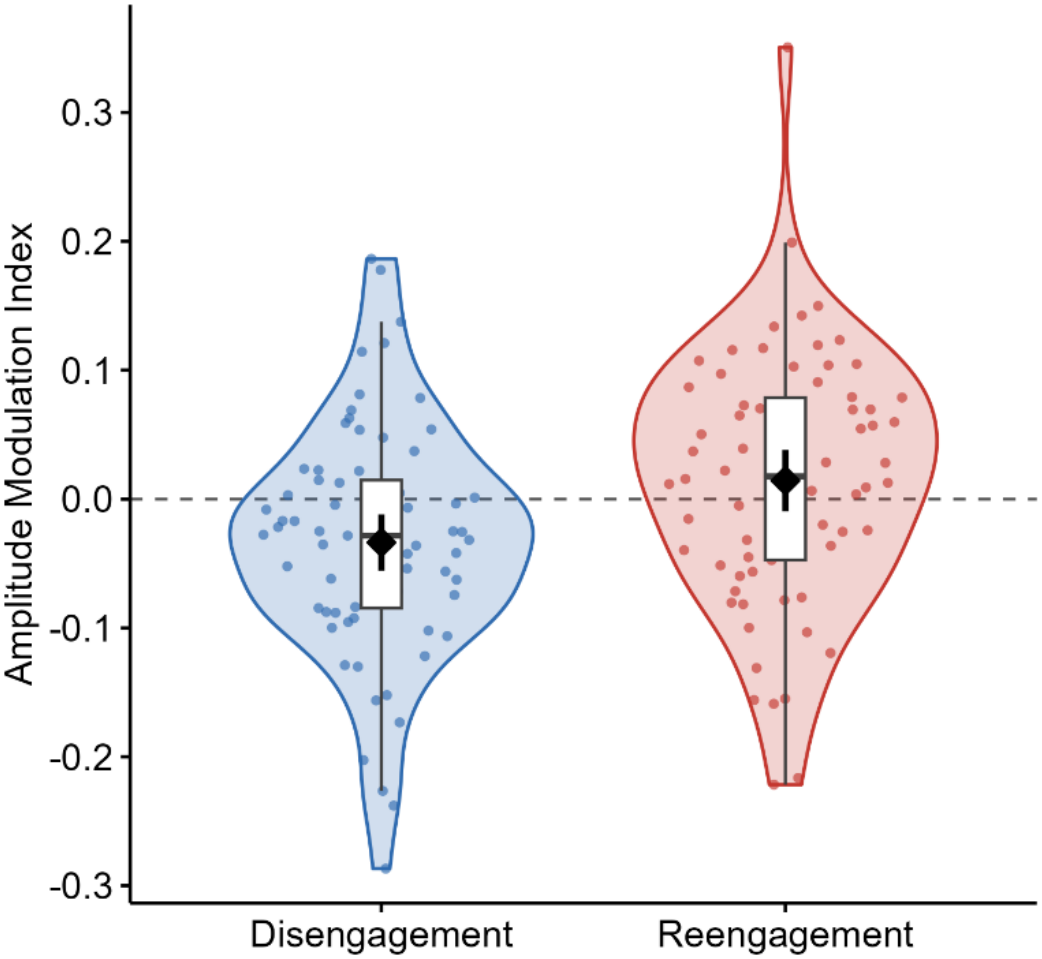
Distribution of the amplitude modulation indices across participants (*N* = 69). Each point represents one participant; violins show the kernel density estimate and boxes the interquartile range, with the group mean and its 95% confidence interval overlaid. The dashed line marks zero, indicating no amplitude modulation; positive values reflect modulation in the direction prescribed by the cue and negative values modulation in the opposite direction. Group means are small relative to the substantial dispersion across participants (see text for tests against zero).

**Figure 4.**
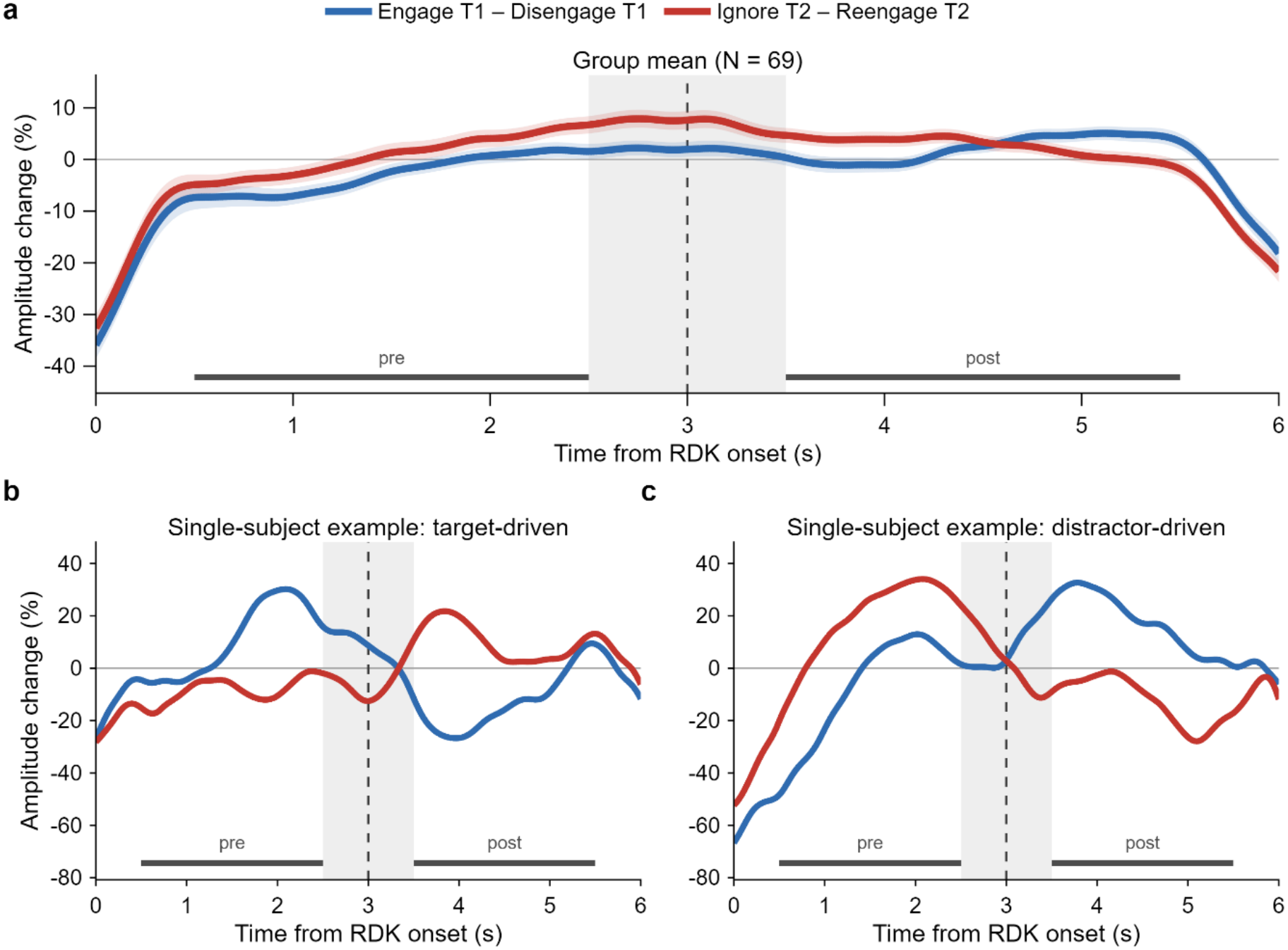
Time course of the ssVEP response in the two attentional conditions, Study 1. Hilbert amplitude envelope of the RESS component, expressed as percentage change from each frequency’s mean over the RDK period and averaged across the two tagging frequencies. Blue: engage target 1 – disengage target 1; red: ignore target 2 – reengage target 2. The dashed line marks the mean target switch (3 s after RDK onset) and the gray band the 2.5–3.5 s interval over which it was jittered; black bars mark the pre- and post-switch analysis windows. (a) Group mean (*N* = 69) ± 1 standard error of the mean. (b, c) Single-participant examples from opposite ends of the continuum: (b) a target-driven pattern, in which the larger response followed the cued target across the switch; (c) a distractor-driven pattern, in which the uncued stimulus elicited the larger response in both windows. Examples were drawn from the extremes of the summed within-window difference between attended and unattended responses (pre-switch: cued target 1 − uncued target 2; post-switch: cued target 2 − uncued target 1), among participants whose two windows agreed in sign, and had comparable signal-to-noise ratios. Traces were smoothed with a 0.78 s moving mean for display; all reported values derive from the FFT analysis windows.

### Signal Quality Does Not Account for Individual Differences

Pearson correlations were computed between individual SNR scores and each AMI. No significant association was found for either AMI_disengagement_ (*r* = .021, *p* = .87) or AMI_reengagement_ (*r* = .031, *p* = .80), indicating that inter-individual differences reflected genuine variation in attentional deployment rather than data quality.

### Associations Between AMI Scores and Self-Report Measures

Individual AMI scores were examined for associations with the self-report measures, with FDR correction applied within each index. AMI_disengagement_ was the more sensitive index: higher AMI_disengagement_, reflecting more efficient disengagement, was associated with lower trait anxiety (*r* = −.345, *q* = .019), fewer depressive symptoms (*r* = −.267, *q* = .039), less expressive suppression (*r* = −.333, *q* = .019), as well as higher attentional control (*r* = .285, *q* = .039), and greater dispositional mindfulness (*r* = .264, *q* = .039), but was unrelated to cognitive reappraisal (*r* = −.044, *q* = .725). AMI_reengagement_ showed the same directional pattern but did not survive correction for any measure (all *q* ≥ .159), the strongest associations being with dispositional mindfulness (*r* = .239) and expressive suppression (*r* = −.243). Spearman rank correlations showed the same direction for all five associations (|*ρ*| = .20–.33), with those for trait anxiety (*ρ* = −.331, *q* = .025) and expressive suppression (*ρ* = −.322, *q* = .025) surviving correction (Figure 5 shows the associations of AMI_disengagement_ with the three maladaptive measures; for the full correlation table and scatter plots, see Supplementary Section S3).

**Figure 5.**
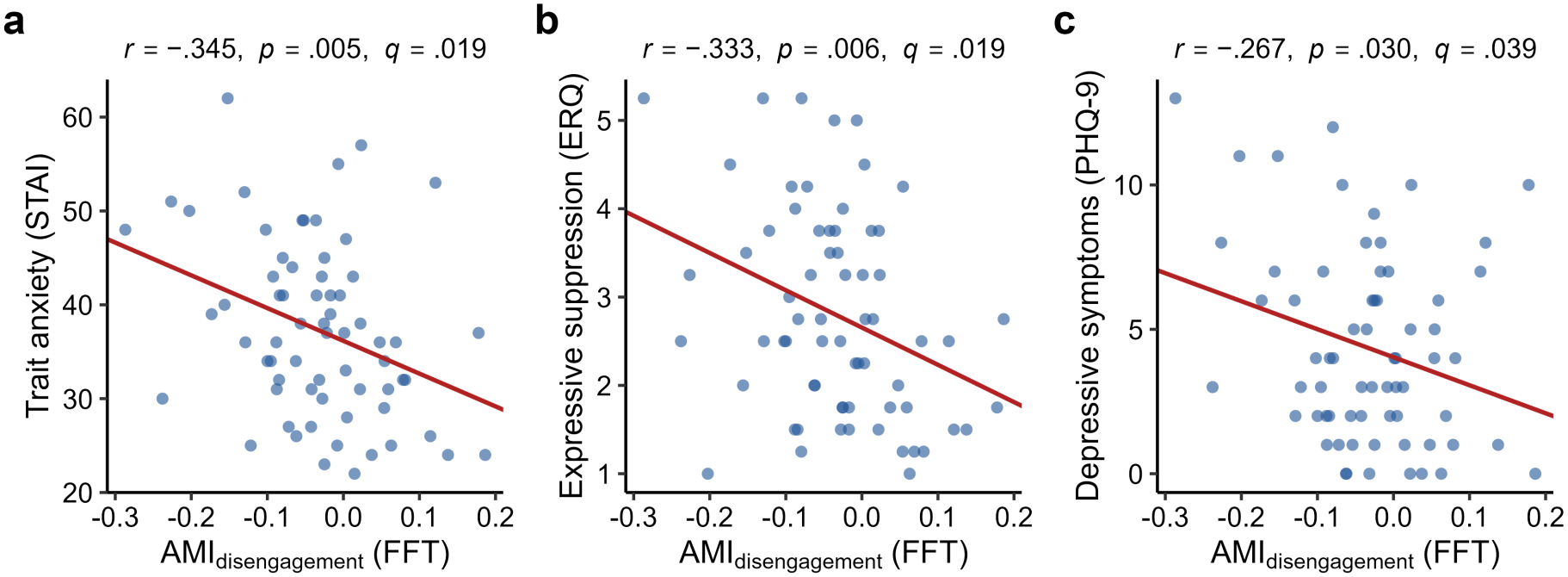
Associations of AMI_disengagement_ with trait anxiety (STAI; a), expressive suppression (ERQ; b), and depressive symptoms (PHQ-9; c) in Study 1 (*N* = 66). Each point represents one participant, and lines show the least-squares fit. Higher AMI_disengagement_ values reflect more efficient disengagement. Each panel gives Pearson *r* with its uncorrected *p* value and its false discovery rate corrected *q* value. Scatter plots for all measures, both indices, and both studies, including the Hilbert-derived versions, are given in Supplementary Figures S1 to S4.

### Alpha Contamination

Alpha correlated with overall ssVEP amplitude (*r* = .54 at the electrode cluster, *r* = .28 on the RESS component) but showed neither contamination signature: the association was statistically indistinguishable at 15 and 17.5 Hz (*r* = .47 vs .53, Williams’s *t p* = .56), ruling out both direct spillage and harmonic contamination, which predict opposite asymmetries. It was moreover already present for alpha measured before any flickering stimulus appeared (pre-RDK baseline, *r* = .53), and it attenuated when responses were spatially filtered or expressed as signal-to-noise ratios (*r* = .16, *p* = .19), indicating between-participant variation in overall signal amplitude rather than spectral overlap. Critically, alpha was unrelated to either modulation index at any electrode set or time window (all |*r*| ≤ .10).

### Interim Discussion

Study 1 was designed to examine whether individual differences in the engagement, disengagement, and reengagement of attention between competing stimuli are related to dispositional psychological functioning. Using a refined paradigm based on Eidelman-Rothman et al. (2025), we again observed individual differences in how attention is allocated at the neural level. Contrary to our expectation, the target-driven pattern of modulation observed previously did not emerge at the group level. A closer examination revealed that participants varied substantially in the way attentional resources were deployed around the target switch, such that modulation in opposing directions cancelled out at the group level. This variability was not attributable to signal quality, as it was unrelated to individual differences in SNR. Individuals ranged along a continuum from an endogenous, target-driven pattern, in which attention was enhanced toward the newly relevant target and withdrawn from the no-longer-relevant one, to an opposite, distractor-driven pattern, in which the distractor overpowered the cued target and commanded greater cortical resources.

Importantly, this variability was psychologically meaningful. Participants whose allocation of attention followed the cued target more closely reported lower trait anxiety, fewer depressive symptoms, less use of expressive suppression, greater attentional control, and greater dispositional mindfulness, whereas cognitive reappraisal was unrelated. These associations were most evident for disengagement from the no-longer-relevant target, while reengagement with the newly relevant one showed the same directional pattern without surviving correction for multiple comparisons.

Of particular interest is the distractor-driven end of this continuum, where the uncued stimulus elicited the larger cortical response. Our control analyses indicate that this does not arise from contamination of the tagged response by endogenous alpha activity. Alpha was unrelated to attentional modulation at any electrode set or time window, its association with overall ssVEP amplitude showed neither of the two asymmetries that spectral leakage or harmonic contamination would predict, and this association was already present for alpha measured before any flickering stimulus appeared. The reversed pattern therefore appears to require an attentional rather than a spectral account, an issue we return to in the General Discussion.

To establish the robustness of these associations, Study 2 tested whether they replicate in an independent sample and, by administering a partly different battery of self-report measures, whether they extend beyond the particular instruments used here. Study 2 also addressed two limitations of the present design. The first is that the task included only two possible targets, so that the identity of the new target was fully determined by that of the current one, leaving open whether the modulation reflected reallocation between the competing stimuli or an anticipatory shift toward an already known target. The second is that the RDKs appeared only after the attentional cue, so that the steady-state response was still building up while attention was first deployed, contributing an attention-independent component to the comparison between the pre- and post-switch windows.

### Study 2

Study 2 implemented three modifications to address these issues. First, we added a third attentional condition in which participants were instructed to attend to both stimuli simultaneously. Because the switch could now direct attention either to the other stimulus or to both, the identity of the new target was no longer determined by that of the current one, and the shift could not be prepared in advance of the cue. Second, the RDKs appeared before the first attentional cue rather than after it, allowing the steady-state response to stabilize before attention was first deployed. Third, participants completed a partly different battery of self-report measures to increase construct validity.

We expected to replicate the individual variability observed in Study 1, including the distractor-driven end of the continuum, and to replicate the association between the ability to reallocate attentional resources as indicated by the task measures and psychological functioning. Since the destination of the switch could no longer be anticipated, such a replication would indicate that these effects do not depend on the predictability of the new target.

## Method

### Participants

Participants were recruited from the university’s psychology department in exchange for course credits, using the same inclusion and exclusion criteria as Study 1. Fifty-three participants were initially recruited, of whom two were excluded prior to analysis: one for low behavioral task performance (see *Behavioral Accuracy*) and one for excessively noisy EEG data. Following EEG analysis, three more participants were further excluded on the basis of ssVEP signal quality, defined as a signal-to-noise ratio more than two standard deviations below the sample mean at either tagging frequency (see Signal-to-Noise Ratio Analysis), giving a final sample of *N* = 48. Five participants in this sample did not complete the self-report battery and one was missing individual questionnaires; the number of participants contributing to each brain–behavior correlation therefore ranged from *N* = 42 to 43 and is reported alongside each coefficient. Of the 43 providing self-report and demographic data the sample consisted of 28 women and 15 men with a mean age of 25.07 years (*SD* = 3.01, range 20–35). The study was approved by the Institutional Review Board of Reichman University, and all participants provided written informed consent prior to participation.

### Experimental Task

The task followed the same general structure as Study 1 with two adaptations. First, trial timing was modified: each trial began with a neutral gray fixation cross presented for 1.5 s (±0.5 s jitter), after which both RDKs appeared simultaneously while the fixation cross remained gray for an additional 1 s. The fixation cross then changed color to red, green, or white, serving as the attentional cue. Red and green cues instructed participants to attend to the corresponding RDK as in Study 1. A white fixation cross constituted an additional condition in which participants were required to attend to both RDKs simultaneously; because the switch could now lead either to the other RDK or to both, the new target could not be anticipated from the current one, addressing cue expectancy as an alternative explanation for the ssVEP dynamics observed in Study 1. Attentional processes specific to the attend-both condition, such as the narrowing and widening of attention, were not examined separately, as they are beyond the scope of the current paper. Following the cue, participants attended to the designated target for 4.5 s (±0.5 s jitter), after which the fixation cross changed color again to signal a target switch. The post-switch attentional phase lasted until RDK offset, on average 3.5 s (±0.5 s jitter), after which participants reported the number of coherent motion events detected (0, 1, or 2). The experiment comprised 90 trials presented across three blocks of 30 trials separated by two rest breaks. All other task parameters were identical to Study 1.

Second, EEG epochs were extended to 11 s to capture the full RDK presentation period (9 s) plus 1 s before and after RDK onset and offset respectively.

### Data Acquisition, Preprocessing, and ssVEP Analysis

Data acquisition, preprocessing, behavioral accuracy scoring, and ssVEP analysis were performed using procedures similar to those described in Study 1, with a few additions and changes.

### ssVEP Amplitude Extraction

Both modulation indices were computed exactly as in Study 1, with the analysis windows repositioned to the present trial timing. For each participant and stimulation frequency, single-trial RESS series were averaged within condition, and amplitude was extracted within two non-overlapping windows defined relative to target onset: a pre-switch window (0.5–2.5 s) and a post-switch window (5.5–7.5 s). Given that the switch occurred on average 4.5 s after target onset with a ±0.5 s jitter, the pre-switch window ended 1.5 s before the earliest possible switch and the post-switch window began 0.5 s after the latest. Window detrending, single-bin FFT amplitude extraction, the two index formulas, their sign conventions, and averaging across stimulation frequencies were all identical to Study 1.

The design was balanced across cue sequences. Because trials containing coherent-motion events were excluded from the ssVEP analysis, as in Study 1, and these events fell slightly more often in red-to-green trials, the retained cells differed by one to two trials on average; both indices were therefore additionally estimated with an equal-*N* bootstrap. On each of 5,000 iterations, trials were subsampled without replacement from each cell to that participant’s smallest cell size and the indices recomputed; the reported estimate is the mean across iterations, with the standard deviation across iterations providing a within-participant dispersion estimate. Because the discrete Fourier transform is linear, each trial’s complex Fourier coefficient at the stimulation frequency was computed once, and the amplitude for a given subsample obtained as the magnitude of the mean of its coefficients. Because the pre-switch window began 1.5 s after RDK onset, the onset build-up documented in Study 1 does not affect the present indices; consistent with this, tagged amplitude showed no main effect of time (Supplementary Section S1.4). A convergent quantification based on the Hilbert envelope is also reported for this study in Supplementary Section S2. Time-varying amplitude was computed as in Study 1, except that the reference *B_f_* was taken over the 8 s from target 1 onset to RDK offset rather than over the whole RDK period, because no target was cued during the first second of the RDK.

### Self-Report Measures

As in Study 1, participants completed a battery of self-report questionnaires following the EEG task.

**Attentional control** was again assessed with the Attentional Control Scale (ACS; Derryberry & Reed, 2002), a 20-item measure of the capacity to concentrate, shift attention, and suppress intrusive thoughts (e.g., “When trying to focus my attention on something, I have difficulty blocking out distracting thoughts”), rated on a 4-point scale (1 = Almost never to 4 = Always), with higher scores indicating better attentional control (α = .86).

**Mindfulness** was evaluated using the Five Facet Mindfulness Questionnaire (FFMQ; Baer et al., 2008), a 39-item measure of five facets of dispositional mindfulness, namely observing, describing, acting with awareness, nonjudging of inner experience, and nonreactivity to inner experience (e.g., “When I do things, my mind wanders off and I’m easily distracted”), rated on a 5-point scale (1 = Never or very rarely true to 5 = Very often or always true), with higher scores indicating greater mindfulness (α = .87). Both the total score and the acting-with-awareness facet (α = .73) were analyzed, the latter because it is closest in content to the MAAS used in Study 1.

**Depression, anxiety, and stress symptoms** over the preceding week were assessed using the Depression Anxiety Stress Scales-21 (DASS-21; Lovibond & Lovibond, 1995), which comprises three 7-item subscales: depression (e.g., “I couldn’t seem to experience any positive feeling at all”; α = .86), anxiety (e.g., “I felt I was close to panic”; α = .74), and stress (e.g., “I found it hard to wind down”; α = .81). Items were rated on a 4-point scale (0 = Did not apply to me at all to 3 = Applied to me very much or most of the time), with higher scores indicating more severe symptoms.

**Difficulties in emotion regulation** were evaluated with the short form of the Difficulties in Emotion Regulation Scale (DERS-18; Victor & Klonsky, 2016), an 18-item measure covering six dimensions of emotion regulation (e.g., “I have difficulty making sense out of my feelings”), rated on a 5-point scale (1 = Almost never to 5 = Almost always), with higher scores indicating greater difficulties in emotion regulation (α = .87).

**Self-compassion** was assessed using the short form of the Self-Compassion Scale (SCS-SF; Raes et al., 2011), a 12-item measure of self-kindness, common humanity, and mindfulness in response to personal difficulties, and of their negative counterparts, self-judgment, isolation, and over-identification (e.g., “I try to be understanding and patient towards those aspects of my personality I don’t like”), rated on a 5-point scale (1 = Almost never to 5 = Almost always), with higher scores indicating greater self-compassion (α = .85).

### Statistical Analysis

Group-level evidence for disengagement and reengagement was assessed by testing each index against zero with two-tailed one-sample *t*-tests, and individual differences characterized by examining their distributions. Bivariate Pearson correlations were then computed between each index and the self-report measures, with Spearman rank correlations reported alongside to confirm that associations were not carried by extreme values. Because questionnaire completeness varied across measures, all correlations were computed on complete pairs and the corresponding *N* reported for each. Because Study 2 was designed to test the associations observed in Study 1, correlations were treated as confirmatory and are reported uncorrected.

## Results

### Behavioral Accuracy

Participants successfully performed the coherent motion detection task (*M* = 0.955, *SD* = 0.052, range: 0.796–1.000). One participant whose accuracy (0.24) fell below the predefined threshold of 0.60 was excluded from all subsequent analyses (see Participants).

### ssVEP Signal Quality

Robust neural entrainment at both stimulation frequencies was confirmed. Clear spectral peaks at 15 and 17.5 Hz were present in the group-averaged FFT amplitude spectrum, with an occipital topography consistent with Study 1 (Figure 6).

**Figure 6.**
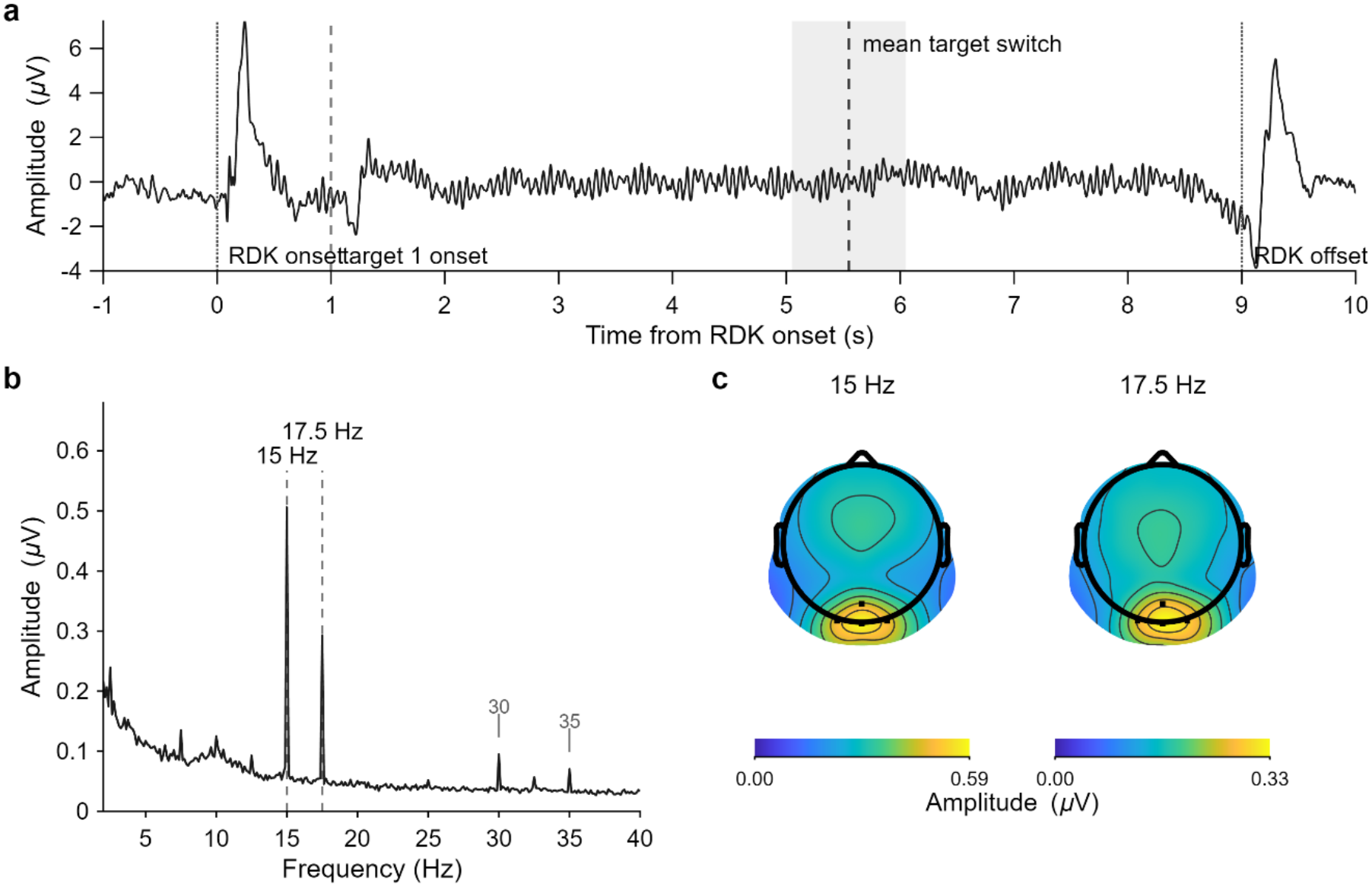
Illustration of the steady-state visual evoked signal in Study 2. (a) Grand-average time-domain waveform from posterior electrodes (O1, Oz, POz, O2), averaged across trials, attentional conditions, and participants. (b) Amplitude spectrum of the trial-averaged data from the same electrodes. Distinct peaks are evident at both stimulation frequencies (15 and 17.5 Hz; dashed lines), together with their second harmonics (30 and 35 Hz). (c) Scalp topographies of response amplitude at each stimulation frequency, averaged across trials, conditions, and participants.

### Group-Level ssVEP Dynamics

AMI_reengagement_ differed significantly from zero (*M* = −0.037, *SD* = 0.080, *t*(47) = −3.22, *p* = .002), while AMI_disengagement_ did not (*M* = −0.026, *SD* = 0.101, *t*(47) = −1.79, *p* = .079). Values computed on the full trial set were essentially identical (*r* = .998 and *r* > .999 with the equal-*N* estimates; disengagement *t*(47) = −1.69, *p* = .097; reengagement *t*(47) = −3.23, *p* = .002), indicating that the results do not depend on equating trial numbers across cells.

### Individual Attentional Profiles

AMI_disengagement_ scores ranged from −0.263 to +0.271 (*M* = −0.026, *SD* = 0.101) and AMI_reengagement_ scores from −0.261 to +0.129 (*M* = −0.037, *SD* = 0.080), with 42% and 35% of participants respectively showing positive values (Figure 7). As in Study 1, this spread confirms pronounced inter-individual variability in how attentional resources were deployed (see Figure 8 for single-participant examples) and motivates the individual-differences analyses reported below.

**Figure 7.**
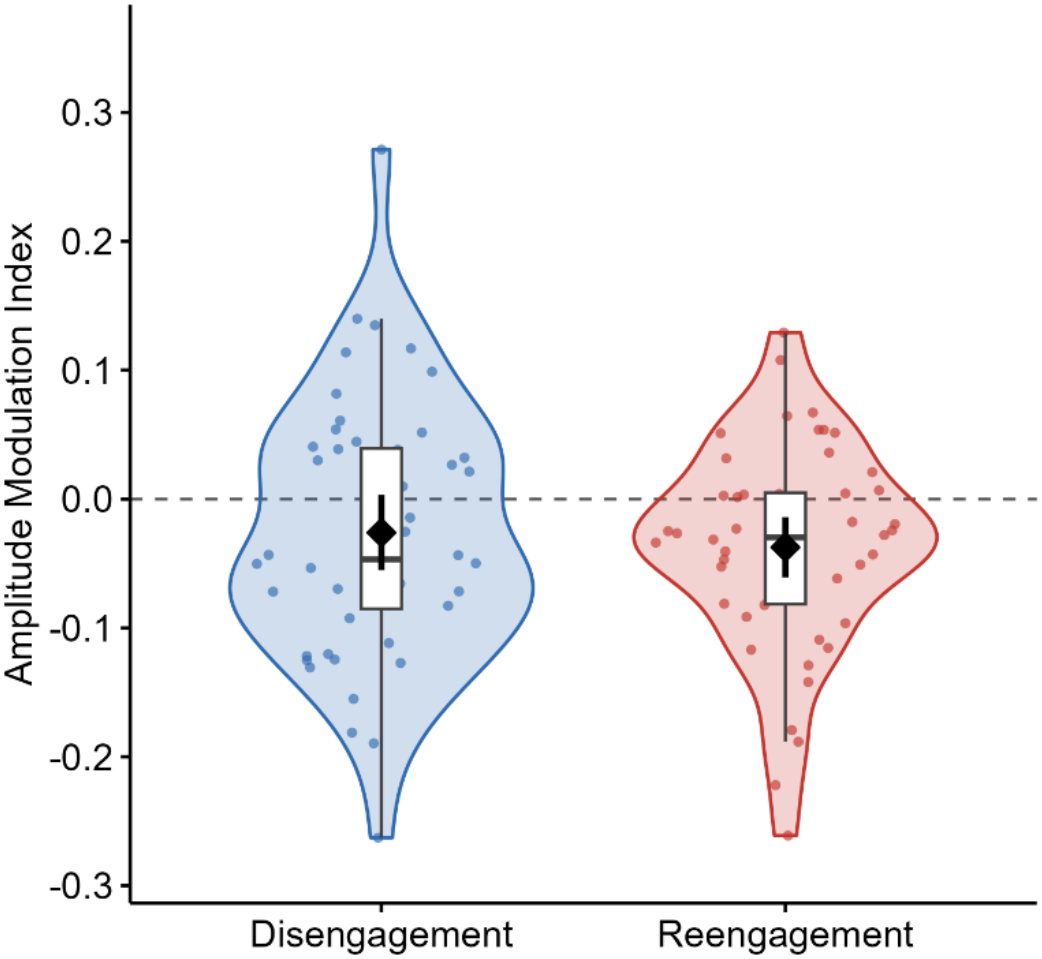
Distribution of the amplitude modulation indices across participants in Study 2 (*N* = 48). Each point represents one participant; violins show the kernel density estimate and boxes the interquartile range, with the group mean and its 95% confidence interval overlaid. The dashed line marks zero, indicating no amplitude modulation; positive values reflect modulation in the direction prescribed by the cue and negative values modulation in the opposite direction. Group means are small relative to the substantial dispersion across participants (see text for tests against zero).

**Figure 8.**
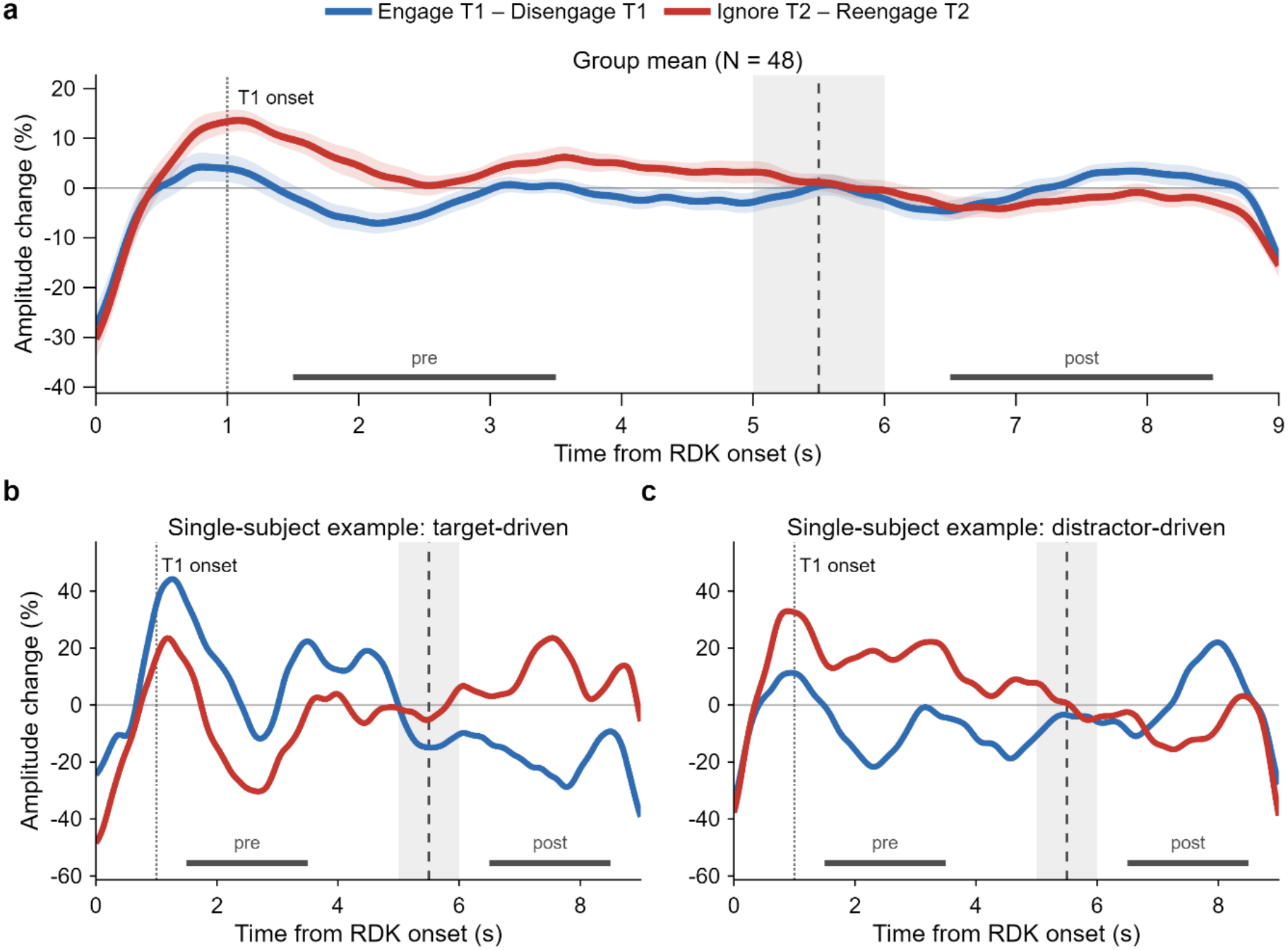
As Figure 4, for Study 2 (*N* = 48). The dotted line marks target 1 onset (1 s after RDK onset); the dashed line marks the mean target switch (5.5 s) and the gray band its 5.0–6.0 s jitter interval. Percentage change is relative to each frequency’s mean over the 8 s from target 1 onset to RDK offset. During the first second the fixation cross was gray and no target was cued, so the two conditions were identical and any separation there reflects noise.

### Alpha Contamination

Posterior alpha showed no evidence of contaminating the tagged responses. Overall ssVEP magnitude was unrelated to alpha at either stimulation frequency (*r* = .07 at 15 Hz and .13 at 17.5 Hz, both *p* > .39), and the two frequencies did not differ (Williams’s *t p* = .68), so neither the direct-spillage prediction (favoring 15 Hz) nor the harmonic-overlap prediction (favoring 17.5 Hz) was supported. The modulation indices were likewise unrelated to alpha and showed no frequency asymmetry (AMI_disengagement_ *r* = .08 vs −.07, *p* = .50; AMI_reengagement_ *r* = −.05 vs −.07, *p* = .94; Supplementary Section S4.3).

### Associations With Self-Report Measures

As in Study 1, individual AMI scores were examined for associations with the self-report measures; all values are reported uncorrected. The two indices dissociated sharply. AMI_disengagement_ was unrelated to any of the measures (all |*r*| ≤ .195, all *p* ≥ .216). By contrast, higher AMI_reengagement_, reflecting more efficient reengagement, was associated with greater mindful acting with awareness (*r* = .344, *p* = .024) and fewer depressive symptoms (DASS depression; *r* = −.347, *p* = .023). Its associations with fewer difficulties in emotion regulation (DERS; *r* = −.276, *p* = .076) and greater self-compassion (SCS; *r* = .248, *p* = .113) were in the same direction but did not reach significance, and it was unrelated to attentional control, the FFMQ total score, and DASS anxiety and stress (all |*r*| ≤ .143, all *p* ≥ .359). Spearman rank correlations confirmed both significant associations (acting with awareness *ρ* = .344, *p* = .024; DASS depression *ρ* = −.362, *p* = .017) and brought those with emotion regulation and self-compassion closer to threshold (*ρ* = −.295, *p* = .057; *ρ* = .291, *p* = .061). More efficient reengagement thus went hand in hand with better psychological functioning, significantly so for acting with awareness and depressive symptoms and in the same direction for emotion regulation and self-compassion, whereas AMI_disengagement_ showed no such associations (for the full correlation table and scatter plots, see Supplementary Section S3).

### General Discussion

Attentional engagement, disengagement, and reengagement, i.e., the enhancement of attention toward a newly relevant object, the withdrawal of resources from one no longer relevant, and the reallocation of those resources to a new target, are fundamental operations by which attention is allocated among competing inputs moment-to-moment allowing a limited nervous system to continually prioritize what is relevant for perception, action, and adaptive functioning (Vervaeke & Ferraro, 2013; Vervaeke et al., 2012).

Building on the paradigm we developed in Eidelman-Rothman et al. (2025), which tracked attentional engagement, disengagement, and reengagement between competing stimuli, and revealed individual differences in how attention is allocated at the neural level, the present studies asked what these individual differences mean. Having established that such differences exist and are not attributable to signal quality (Eidelman-Rothman et al., 2025), our aim here was to examine whether the way an individual allocates attentional resources in this task is related to their trait-level characteristics, and specifically to adaptive and maladaptive psychological functioning. To this end, we refined the paradigm and examined this question across two independent studies, relating individual performance to self-report dispositional measures. Although both the task parameters and the questionnaire batteries differed between the studies, the central pattern recurred across them. In both studies, individuals varied along a continuum ranging from an endogenous, target-driven pattern (in which endogenous attention was enhanced toward the newly relevant target and withdrawn from the no-longer-relevant one), to an opposite, distractor-driven pattern (in which the distractor overpowered the cued target and commanded greater cortical resources across the trial), even though in Study 2 the new target could no longer be anticipated from the current one. Critically, in both studies this variability was meaningfully related to psychological functioning, such that a more target-adherent profile (i.e., higher AMIs, reflecting ssVEP modulation that followed the cue) was associated with more adaptive functioning, whereas the opposite pattern characterized its maladaptive end.

Taken across the two studies, individual differences in target adherence were related to a range of dispositional self-report measures, spanning attentional control, mindfulness, anxiety, depression, and emotion regulation. Beyond this overall profile, because the paradigm decomposes the attentional shift into its component operations, we were able to examine disengagement and reengagement separately, rather than only as a single composite adherence score. This demonstrates a particularly meaningful advantage of this approach: it allows not only to follow continuously the overall pattern of attentional allocation between target and distractor, but also to isolate specific attentional shifts, such as disengagement and reengagement. This ability to examine the component operations separately, rather than only as a single composite, speaks directly to ongoing questions in the attention literature and provides direct tools to address them (Cisler & Koster, 2010; Grafton & MacLeod, 2014; Pike et al., 2020).

These associations, while consistent in their general direction, were not uniform across the two studies. The overall link between target adherence and self-reported functioning recurred throughout, yet the specific measures that reached significance shifted somewhat with the quantification method (FFT or Hilbert envelope) and with the design of each study. This is perhaps unsurprising, given the broad literature reporting that neural indices and self-report measures tend to correlate only modestly (Eidelman-Rothman et al., 2019; Marek et al., 2022; Patrick et al., 2019). Importantly, what remained stable across these variations was the broader coupling between how efficiently attention was allocated and the adaptive-to-maladaptive dimension of self-report, even as its precise expression varied.

Strengthening this coupling further, and stabilizing which associations emerge, will likely require pairing the paradigm with less noisy individual measures, such as behavioral performance and clinical assessment, which would allow these neural indices to be related to more reliable markers of psychological functioning and, in turn, to a more rigorous test of the models linking specific attentional operations to specific facets of mental health.

Of particular interest is the lower end of the target-adherence continuum, where some participants displayed a reversed, distractor-adherent pattern. Here, rather than following the cue, the distractor commanded greater cortical resources than the cued target across the sustained duration of the trial, providing a neural-level expression of a distractor overpowering the endogenously selected target, an imbalance that has been proposed as a core feature of both anxiety and depression (De Raedt & Koster, 2010; Eysenck et al., 2007; Lazarov et al., 2018; Mennen et al., 2019; Okon-Singer, 2018; Wieser & Keil, 2020).

Critically, this pattern emerged in a paradigm built from entirely neutral stimuli, two overlapping random dot kinematograms differing only in color and flicker frequency, with no emotional, threatening, or personally relevant content. The prioritization of the distractor is therefore unlikely to be driven by bottom-up salience or by the emotional significance that prioritizes affective stimuli in other paradigms (Bradley et al., 2012; de Echegaray et al., 2024; Okon-Singer et al., 2013); rather, it appears to reflect a failure of top-down attentional control to maintain target priority against a neutral competitor. In this sense, our findings align with the position that the attentional imbalance characterizing anxiety and depression reflects a core deficit in attentional control that extends beyond emotional contexts, rather than only an emotion-specific bias (Ansari & Derakshan, 2011; Eysenck et al., 2023; Owens et al., 2012).

This reversed, distractor-adherent pattern is not unprecedented in the frequency-tagging literature, where several studies have reported attenuated or even reversed attentional modulation. Chen et al. (2003), using magnetoencephalography (MEG) at 7.41 and 8.33 Hz, found that when attentional scope was narrowed and active suppression of flanking distractors was required, the steady-state response to the attended stimulus was suppressed relative to the unattended one (at the group level), which they attributed to inhibitory mechanisms that outweigh enhancement under a narrow focus. Ding et al. (2006), testing frequencies from 2.5 to 20 Hz, found that this reversed modulation (also detected at the group level) was specific to the lower alpha band (8 to 10 Hz) and emerged only when a competing stimulus was presented foveally. Most directly, Gulbinaite et al. (2019) mapped attentional modulation across 3 to 80 Hz and found that the reversed effect was confined to the alpha band, suggesting that it may reflect a superposition of attention-related changes in endogenous alpha activity onto the tagged response. Several features of our data make such an alpha-superposition account unlikely here. First, our stimulation frequencies of 15 and 17.5 Hz lie well outside the alpha range. Second, the association between alpha and the tagged response showed neither of the frequency asymmetries that spectral leakage or harmonic contamination would predict, and alpha was unrelated to the modulation indices. Third, our analyses were computed on the evoked, trial-averaged response rather than the induced signal, further limiting the contribution of non-phase-locked alpha activity (elaborated in the Results and Supplementary Section S4). To the best of our knowledge, the studies reported here are the first to observe a reversed pattern of attentional allocation at non-alpha stimulation frequencies with a neutral distractor (for related findings with emotional distractors, see Wieser et al., 2012; Woody et al., 2017), and the first to relate individual differences along such a continuum, during cue-driven shifts of attention, to a broad range of measures of psychological functioning; while Chen et al. (2003) noted comparable individual differences in their own data, they did not examine what these might reflect psychologically.

Regarding psychological functioning, the self-report measures that tracked variation along this continuum fell into two broad clusters, one adaptive and one maladaptive. On the adaptive side, higher target adherence was associated with greater self-reported attentional control and with mindfulness-related constructs, such as mindful awareness and, at trend level, self-compassion. These associations are particularly meaningful theoretically.

Mindfulness practice fosters the capacity to direct attention intentionally, sustain it on a chosen object, and update it flexibly as goals change (Lutz et al., 2008; Malinowski, 2013). Within frameworks that map the specific attentional skills cultivated across different practices (The Mindfulness Map; Levit-Binnun et al., 2021), the awareness-related facets that correlated with target adherence in our task correspond closely to the Map’s first practice group, which cultivates attention to present-moment experience by noticing when attention has drifted and bringing it back, precisely what our task demands at the neural level. The finding that target adherence related not only to mindful awareness but also, at trend level, to self-compassion is notable in this regard, pointing to a possible connection between inward-directed self-regulation and the outward-directed attentional control captured by our task, one that we believe warrants further investigation.

On the maladaptive side, higher target adherence was associated with lower levels of anxiety and depression and with less use of expressive suppression, as well as, at trend level, fewer difficulties in emotion regulation. These associations connect directly to a substantial body of evidence indicating that attentional-control deficits in anxiety and depression, including difficulty inhibiting irrelevant information, are not confined to emotional material but extend to neutral contexts (Ansari & Derakshan, 2011; Berggren & Derakshan, 2014; Fuggetta et al., 2025; Hu et al., 2023; Owens et al., 2012; Snyder, 2013), and that a reduced capacity to resist distraction has been related to a range of maladaptive outcomes, including rumination, worry, and hypervigilance (Bar-Haim et al., 2007; De Lissnyder et al., 2011; Eysenck et al., 2023; Yaroslavsky et al., 2019). A feature shared across these conditions is a difficulty in preventing internally generated or no-longer-relevant content from capturing attentional resources (Amir & Bernstein, 2022), and the sustained neural signature of distractor prioritization at the lower end of our continuum may reflect this same vulnerability, here expressed against an external, neutral competitor. It is important to note, however, that our samples consisted of healthy participants with subclinical symptom levels, and these associations should therefore be regarded as suggestive rather than conclusive. Establishing whether the distractor-adherent profile is elevated in, and clinically meaningful for, anxiety, depression, and emotion-regulation difficulties will require examining populations with elevated or diagnosable symptoms, which we consider an essential next step for clarifying what this pattern reflects.

Several limitations should be considered when interpreting these findings. First, the cross-sectional design of both studies leaves the direction of the observed associations undetermined; it is possible that difficulties in attentional control precede and contribute to poorer mental health, that the experience of anxiety, depression, and stress itself degrades attentional control, or that both arise from shared underlying dispositions. Second, as noted above, both studies recruited healthy university samples with subclinical symptom levels, so the extent to which these findings generalize to clinical populations remains to be established. Third, the behavioral index we used, an end-of-trial count of detected coherent-motion events, was chosen deliberately in order to keep the post-cue and switch periods free of motor- and response-related contamination of the tagged response; the cost of this choice is that the measure is relatively coarse, capturing accuracy only in aggregate rather than moment-to-moment. Future designs could incorporate a speeded, trial-level detection response to yield reaction-time and error measures that could be linked to the neural allocation profile as it unfolds, provided that the accompanying motor activity is windowed or modeled so as not to contaminate the ssVEP. Fourth, not all of the associations with self-report measures replicated across the two studies, with certain measures relating to disengagement versus reengagement in one study but not the other. Consistent with previous difficulties to associate self-report scales with neural markers (Eidelman-Rothman et al., 2019; Patrick et al., 2019), this unevenness underscores the need for consistent, well-matched measures across studies before the boundaries of these associations can be firmly drawn. A further, more technical limitation concerns the normalization of the neural response across conditions. In Eidelman-Rothman et al. (2025), each trial always contained two frequencies that remained entirely unattended within one of the conditions, which provided a stable reference for normalization; in the present design, by contrast, no frequency remained fully unattended at every point in the trial, which constrains the normalization and is an aspect of the paradigm to be improved in future work. Finally, the mechanism underlying the lower, distractor-adherent end of the continuum remains to be clarified; whether it reflects a chronic attentional bias, a failure to sustain a top-down attentional set, or a habitually narrow attentional aperture with dominant inhibitory processing, a profile that would resonate with the narrowed attentional focus linked to rumination and negative mood (Fang et al., 2017; Whitmer & Gotlib, 2013), cannot be resolved from the present data, and dissociating these accounts is an important direction for future work.

The present findings carry implications for both basic and applied work on attentional control and mental health, as well as for the interventions designed to target it. At the most basic level, they demonstrate that individual differences in the way attentional resources are allocated during a sustained switching task are systematically related to psychological functioning, and that these differences can be captured neurophysiologically within a compact and feasible paradigm. This raises the possibility of using the Amplitude Modulation Indices (AMIs) as sensitive, individual-level markers of attentional control, both in research and, in time, in clinical settings, complementing existing behavioral and self-report approaches with a continuous neural measure that does not depend on subjective report. A particularly important next step will be to examine whether attentional training modulates these measures, and whether such modulations mediate improvements in mental-health outcomes. This question is relevant not only to mindfulness-based interventions, which have long positioned attentional control as a central mechanism of change (Alsubaie et al., 2017; Lutz et al., 2008; Malinowski, 2013; Wielgosz et al., 2019), but also to other forms of attentional training, such as attention bias modification and the attention training technique (Bar-Haim, 2010; Hakamata et al., 2010; Knowles et al., 2016; Wells, 1990). A further promising direction would be to extend the paradigm into emotional contexts, for example by using affectively charged stimuli (Dolcos et al., 2020; Müller et al., 2008; Wieser et al., 2012) or by conditioning one of the streams to become threat-relevant (e.g., through pairing with aversive stimulation; Miskovic & Keil, 2012; Stegmann et al., 2020; Stegmann et al., 2023), thereby testing whether the same allocation dynamics govern competition when the competitor carries emotional weight.

Taken together, across two independent studies using a refined ssVEP paradigm, we found that individuals differ in how they allocate attentional resources during target switching, from an endogenous, target-driven pattern to an opposite, distractor-driven one, and that this variation maps onto adaptive and maladaptive self-reported psychological functioning, with the distractor-driven pattern echoing, at the neural level and with entirely neutral stimuli, the attentional imbalance implicated in anxiety, depression, and emotion regulation difficulties. In demonstrating that a compact neural index of moment-to-moment attentional control tracks meaningful individual differences in mental health, these studies position attentional dynamics as a promising target for both measurement and intervention.

## Acknowledgments

We sincerely thank Amotz Taub-Tabib, whose insight and generous help contributed greatly to this work. We are also deeply grateful to our research assistants, Adi Gnapp, Eden Tzadik, Gal Givon, Dror Segev, Mohamad Badeer, Karin Novitsky, Raz Morad, and Ofri Zuckerman, whose dedication, hard work, and care throughout data collection made these studies possible.

