## Supplementary Material for "Studying Individual Patterns in Attentional Shifts Using Steady-State Visual Evoked Potentials and Their Relations to Mental Health"

#### Supplementary Section S1. Response build-up and drift-corrected reanalysis

##### S1.1 Build-up of the ssVEP response.

Both modulation indices contrast amplitudes measured at two different time points and are therefore sensitive to any change in response magnitude across the trial that is independent of attention. Such a change is present in Study 1. Averaging the two attentional conditions, so that any attentional modulation cancels, the tagged-frequency envelope rose steadily across the pre-switch window (15 Hz: +0.023 µV/s, $t(68) = 5.91$, $p < .001$; 17.5 Hz: +0.010 µV/s, $t(68) = 3.22$, $p = .002$) and had reached plateau by the post-switch window at 15 Hz (−0.004 µV/s, $t(68) = -1.44$, $p = .154$), whereas at 17.5 Hz it was still rising, though more slowly (+0.007 µV/s, $t(68) = 3.04$, $p = .003$). Across the four amplitude values this produced a mean pre-to-post increase of 0.025 µV ($t(68) = 4.37$, $p < .001$), equivalent to 5.1% of mean tagged amplitude. Per-window detrending reduced but did not remove it (0.020 µV, $t(68) = 3.56$, $p < .001$), as expected: a single-bin Fourier amplitude is exactly invariant to a constant offset and only weakly sensitive to a linear ramp. This build-up reflects the steady-state response approaching asymptote after stimulus onset. Because the target switch was jittered between 2.5 and 3.5 s, the pre-switch window could not be placed later without overlapping the switch.

##### S1.2 The effect on the Amplitude Modulation Indices.

The build-up affects the two indices ($AMI_{disengagement}$ and $AMI_{reengagement}$) with opposite sign: it is subtracted from the disengagement numerator and added to the reengagement numerator. It therefore deflates $AMI_{disengagement}$ and inflates $AMI_{reengagement}$ by the same amount, and accounts for the group-level deviation from zero reported in the main text.

S1.3 Drift-corrected reanalysis. To verify that the reported associations do not depend on this component, we recomputed both indices after subtracting, per participant and stimulation frequency, $d = [(A_{disengage} + A_{reengage}) − (A_{engage} + A_{ignore})]/2$ from the two post-switch cells. This zeroes the pre-to-post difference by construction.

**Table S1**

*Group-Level Indices and Their Associations With Self-Report Measures Before and After Drift Correction (Study 1)*

| Measure | Detrended | Drift corrected |
| --- | --- | --- |
| Group-level test ($M$, $t$ test) | | |
| $AMI_{disengagement}$ | $−0.034$, $t(68) = −3.08$, $p = .003$ | $−0.011$, $t(68) = −1.04$, $p = .303$ |
| $AMI_{reengagement}$ | $0.014$, $t(68) = 1.20$, $p = .234$ | $−0.009$, $t(68) = −0.87$, $p = .386$ |
| Correlation with $AMI_{disengagement}$ ($r$) | | |
| Mindfulness (MAAS) | .264 | .313 |
| Attentional control (ACS) | .285 | .285 |
| ERQ reappraisal | −.044 | −.030 |
| ERQ suppression | −.333 | −.346 |
| Trait anxiety (STAI) | −.345 | −.308 |
| Depression (PHQ-9) | −.267 | −.239 |

*Note.* Group-level tests: $N = 69$; correlations: $N = 66$. Drift correction is described in Section S1.3.

The associations were essentially unchanged, indicating that they are not driven by individual differences in the onset build-up.

Subtracting d makes the two indices algebraically equivalent: both numerators reduce to $[(A_{engage} − A_{disengage}) + (A_{reengage} − A_{ignore})]/2$, that is, the attention main effect averaged across time points. Empirically the two indices correlate at $r = .38$ before correction and $r = .97$ after it ($r = .37$ and .99 for the Hilbert-derived versions). Corrected indices can therefore no longer be interpreted as separable component processes, which is the central purpose of the decomposition.

#### S1.4 Drift-correction analysis in Study 2.

No equivalent correction was required for Study 2. Because the pre-switch window began 1.5 s after RDK onset, the response had already reached plateau, and a 2 (attention) × 2 (time) repeated-measures ANOVA showed no main effect of time, $F(1,47) = 0.34$, $p = .565$.

### Supplementary Section S2. Convergent quantification using the Hilbert envelope

#### S2.1 Method.

The condition-averaged RESS waveform was band-pass filtered around each stimulation frequency (zero-phase Butterworth, order 13, tag ± 0.5 Hz) and Hilbert-transformed to obtain the instantaneous amplitude envelope. Envelope means were taken over the same pre- and post-switch windows used for the spectral analysis, giving the same four amplitude values per stimulation frequency, and both indices were computed with identical formulas and sign conventions. Because each index is a ratio of two cells at a single stimulation frequency, any per-frequency scaling cancels; the indices are therefore computed directly on the envelope amplitudes, and the percent-change normalization used for the illustrative time courses does not enter them.

#### S2.2 Compatibility of Amplitude Modulation Indices derived from Hilbert versus FFT.

The two quantifications agreed closely: $r = .943$ ($\text{AMI}_{\text{disengagement}}$) and .952 ($\text{AMI}_{\text{reengagement}}$) in Study 1, and $r = .965$ and .907 in Study 2, respectively.

**Table S2**

*Associations of $AMI_{disengagement}$ With Self-Report Measures Under Both Quantifications (Study 1)*

| | FFT | | Hilbert | |
| --- | --- | --- | --- | --- |
| Measure | $r$ | $q$ | $r$ | $q$ |
| Mindfulness (MAAS) | .264 | .039 | .291 | .026 |
| Attentional control (ACS) | .285 | .039 | .309 | .023 |
| ERQ reappraisal | −.044 | .725 | −.037 | .765 |
| ERQ suppression | −.333 | .019 | −.394 | .006 |
| Trait anxiety (STAI) | −.345 | .019 | −.360 | .009 |
| Depression (PHQ-9) | −.267 | .039 | −.219 | .092 |

*Note.* $N = 66$. $q$ = false discovery rate corrected $p$ (Benjamini & Hochberg, 1995), within each index across the six measures.

**Table S3**

*Associations of* $AMI_{reengagement}$ *With Self-Report Measures Under Both Quantifications (Study 2)*

| | FFT | | Hilbert | |
| --- | --- | --- | --- | --- |
| Measure | $r$ | $p$ | $r$ | $p$ |
| FFMQ acting with awareness | .344 | .024 | .295 | .054 |
| DASS depression | −.347 | .023 | −.393 | .009 |
| DERS | −.276 | .076 | −.352 | .022 |
| Self-compassion (SCS) | .248 | .113 | .295 | .058 |

*Note.* $N = 43$ (42 for DERS and self-compassion). $p$ values are uncorrected.

Every association preserved its direction under both quantifications, and disengagement remained null throughout in Study 2 (all $|r| \leq .195$). Three coefficients crossed the significance threshold in different directions: in Study 1 the association with depressive symptoms weakened from $q = .039$ to $q = .092$, and in Study 2 acting with awareness weakened ($p = .024$ to $.054$) while difficulties in emotion regulation strengthened ($p = .076$ to $.022$). The Hilbert-derived indices were somewhat stronger overall.

##### S2.3 Equal-$N$ bootstrap versus all trials (Study 2).

In Study 2 the cells entering the indices differed slightly in their number of trials, so the reported indices are the means of an equal-$N$ bootstrap (see the main text). Indices computed on all available trials agreed almost perfectly with the bootstrap estimates ($\mathrm{AMI}_{\mathrm{disengagement}}$ $r =$

.998; $AMI_{reengagement}$ $r > .999$; $N = 48$), and the group-level tests were unchanged ($AMI_{disengagement}$: $t(47) = -1.69$, $p = .097$ with all trials vs $t(47) = -1.79$, $p = .079$ bootstrapped; $AMI_{reengagement}$: $t(47) = -3.23$ vs $-3.22$, both $p = .002$). The associations with the self-report measures were likewise unchanged: across the 16 correlations of the two indices with the eight measures ($N = 43$; 42 for DERS and self-compassion), $r$ changed by .006 on average and by .015 at most, and no association changed its significance (e.g., acting with awareness $r = .345$, $p = .023$ with all trials vs $r = .344$, $p = .024$ bootstrapped; DASS depression $r = -.345$, $p = .024$ vs $r = -.347$, $p = .023$).

#### Supplementary Section S3. Full correlation tables and scatter plots

Tables S4 and S5 give the complete correlation matrices for both studies: both modulation indices against every self-report measure, with Pearson and Spearman coefficients, uncorrected $p$ values, false discovery rate corrected $q$ values where applicable, and the number of participants contributing to each coefficient. Figures S1–S4 show the corresponding scatter plots, with the FFT- and Hilbert-derived indices plotted side by side for each measure.

**Table S4**

*Correlations of Both Modulation Indices With All Self-Report Measures (Study 1)*

| | FFT | | Hilbert | |
| --- | --- | --- | --- | --- |
| Measure | $r$ | $\rho$ | $r$ | $\rho$ |
| $AMI_{disengagement}$ | | | | |
| Mindfulness (MAAS) | .264 (.032, .039) | .223 (.072, .108) | .291 (.018, .026) | .245 (.048, .072) |
| Attentional control (ACS) | .285 (.020, .039) | .242 (.050, .100) | .309 (.012, .023) | .293 (.017, .034) |
| ERQ reappraisal | −.044 (.725, .725) | −.080 (.525, .525) | −.037 (.765, .765) | −.061 (.625, .625) |
| ERQ suppression | −.333 (.006, .019) | −.322 (.008, .025) | −.394 (.001, .006) | −.367 (.002, .007) |
| Trait anxiety (STAI) | −.345 (.005, .019) | −.331 (.007, .025) | −.360 (.003, .009) | −.373 (.002, .007) |
| Depression (PHQ-9) | −.267 (.030, .039) | −.197 (.114, .136) | −.219 (.077, .092) | −.189 (.128, .154) |
| $AMI_{reengagement}$ | | | | |
| Mindfulness (MAAS) | .239 (.053, .159) | .205 (.099, .297) | .238 (.055, .328) | .228 (.065, .208) |

| | FFT | | Hilbert | |
| --- | --- | --- | --- | --- |
| Measure | $r$ | $\rho$ | $r$ | $\rho$ |
| Attentional control (ACS) | .139 (.266, .399) | .102 (.414, .557) | .087 (.489, .572) | .093 (.459, .502) |
| ERQ reappraisal | −.037 (.767, .767) | −.052 (.677, .677) | −.088 (.481, .572) | −.095 (.448, .502) |
| ERQ suppression | −.243 (.049, .159) | −.233 (.060, .297) | −.195 (.117, .352) | −.225 (.069, .208) |
| Trait anxiety (STAI) | −.170 (.172, .343) | −.137 (.274, .548) | −.130 (.297, .572) | −.117 (.351, .502) |
| Depression (PHQ-9) | −.096 (.442, .531) | −.092 (.464, .557) | −.071 (.572, .572) | −.084 (.502, .502) |

*Note.* $N = 66$. Each cell gives the coefficient followed by the uncorrected $p$ and the $q$ value, false discovery rate corrected within each index across the six measures.

#### Table S5

*Correlations of Both Modulation Indices With All Self-Report Measures (Study 2)*

| | FFT | | Hilbert | |
| --- | --- | --- | --- | --- |
| Measure | $r$ | $\rho$ | $r$ | $\rho$ |
| $AMI_{disengagement}$ | | | | |
| FFMQ total | −.101 (.521) | −.183 (.241) | −.061 (.699) | −.118 (.451) |
| FFMQ acting with awareness | .056 (.720) | .051 (.744) | .073 (.644) | .068 (.663) |
| Attentional control (ACS) | .060 (.702) | .043 (.783) | .109 (.485) | .095 (.546) |
| DASS depression | −.035 (.821) | .007 (.966) | −.059 (.709) | −.021 (.895) |
| DASS anxiety | .079 (.614) | .114 (.467) | .060 (.702) | .077 (.625) |
| DASS stress | −.095 (.546) | −.065 (.678) | −.169 (.280) | −.138 (.379) |
| DERS | .195 (.216) | .109 (.492) | .116 (.463) | .045 (.776) |
| Self-compassion (SCS) | −.177 (.263) | −.239 (.128) | −.109 (.492) | −.154 (.330) |
| $AMI_{reengagement}$ | | | | |
| FFMQ total | .117 (.455) | .122 (.437) | .046 (.771) | .039 (.803) |
| FFMQ acting with awareness | .344 (.024) | .344 (.024) | .295 (.054) | .249 (.108) |
| Attentional control (ACS) | −.113 (.473) | −.032 (.839) | −.035 (.824) | −.072 (.645) |
| DASS depression | −.347 (.023) | −.362 (.017) | −.393 (.009) | −.379 (.012) |
| DASS anxiety | −.143 (.359) | −.095 (.542) | −.246 (.111) | −.122 (.435) |
| DASS stress | −.134 (.391) | −.140 (.370) | −.229 (.140) | −.188 (.226) |
| DERS | −.276 (.076) | −.295 (.057) | −.352 (.022) | −.303 (.051) |
| Self-compassion (SCS) | .248 (.113) | .291 (.061) | .295 (.058) | .245 (.117) |

*Note.* $N = 43$ (42 for DERS and self-compassion). Each cell gives the coefficient followed by the uncorrected $p$.

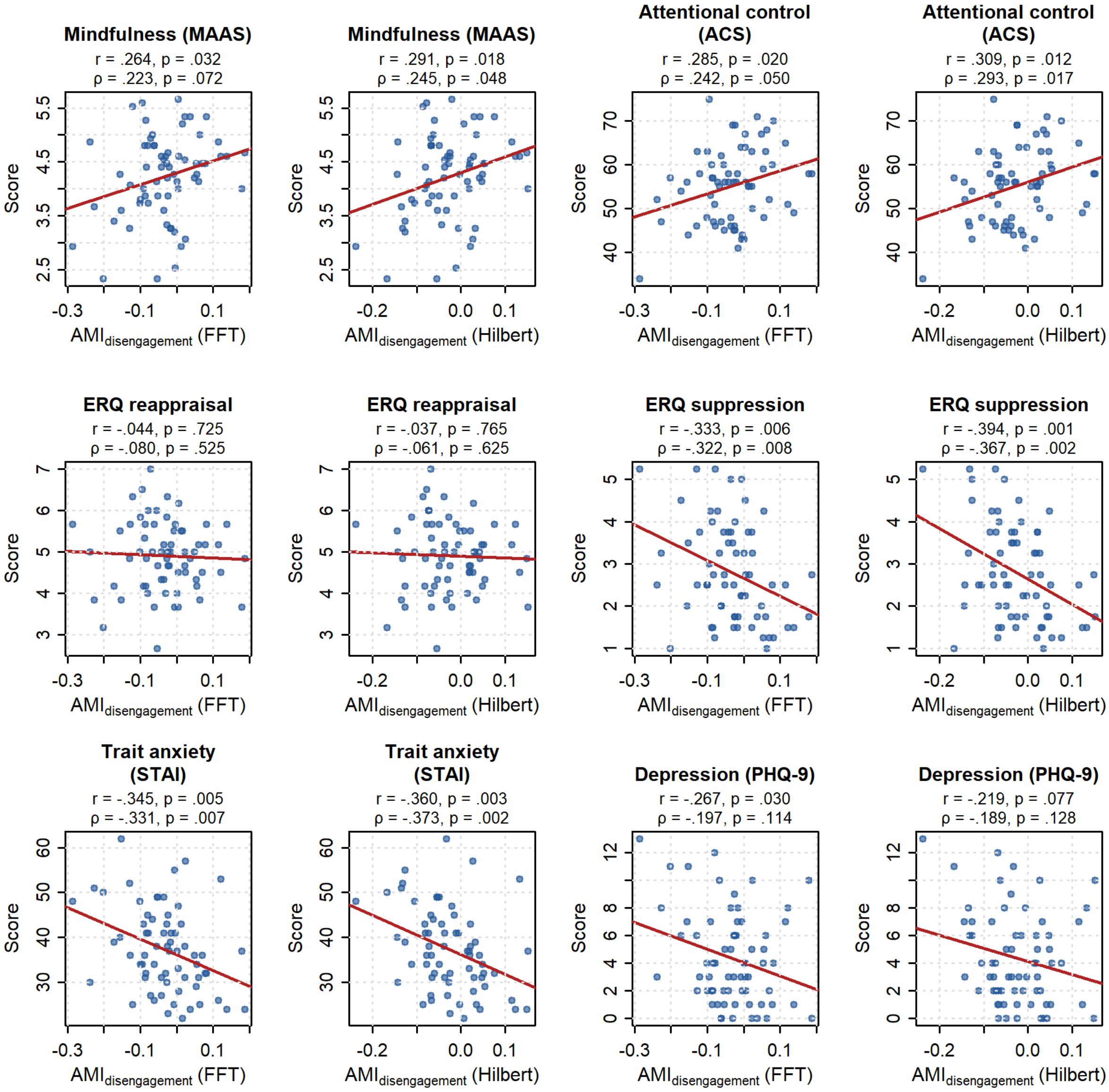


Figure S1. Study 1, $AMI_{disengagement}$ against each self-report measure ($N = 66$). For each measure, the FFT-derived index (left) and the Hilbert-derived index (right) are shown side by side; each panel gives Pearson $r$ and Spearman $\rho$ with uncorrected $p$ values, and lines show the least-squares fit.

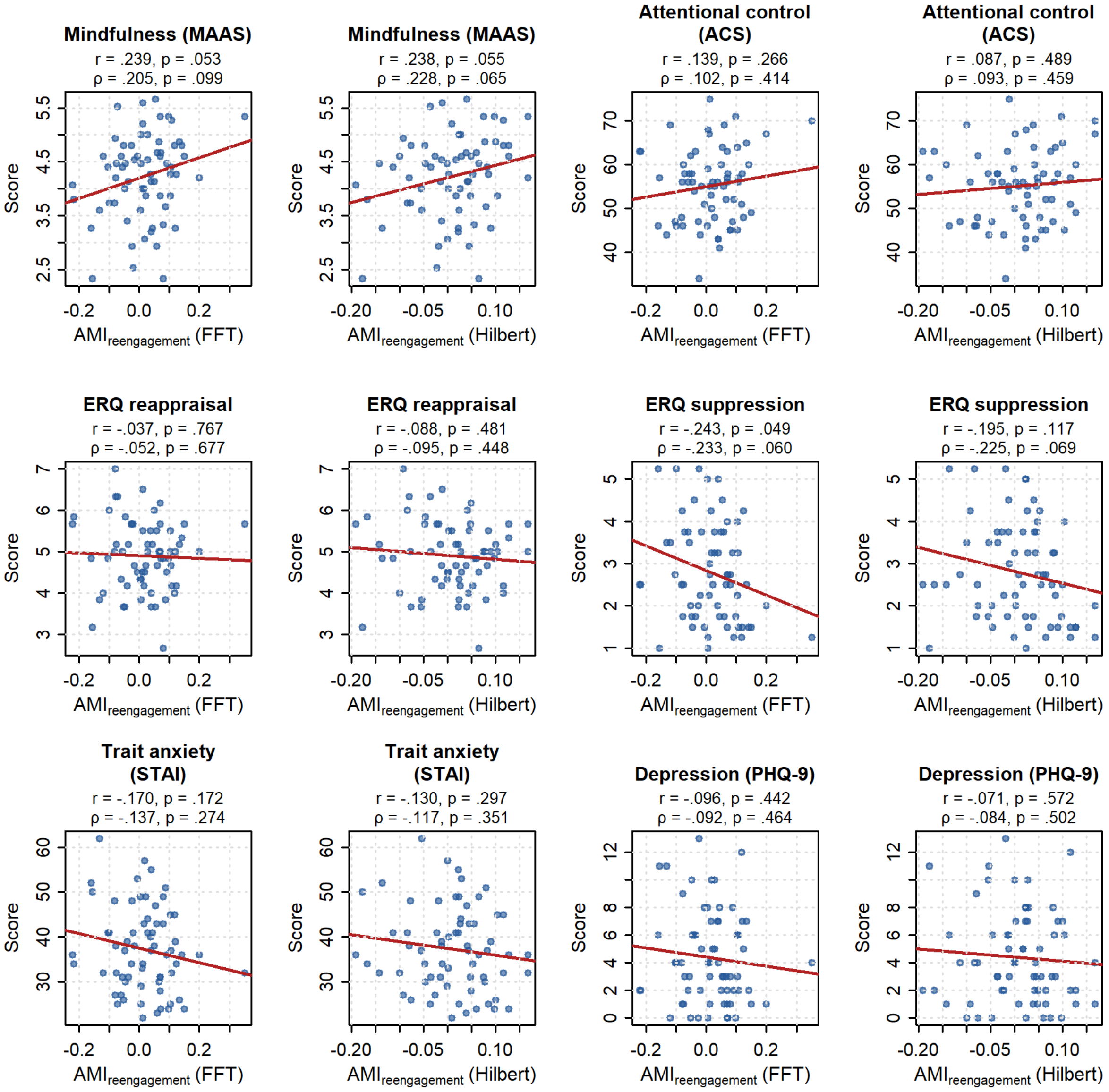


Figure S2. Study 1, $AMI_{reengagement}$ against each self-report measure ($N = 66$), as in Figure S1.

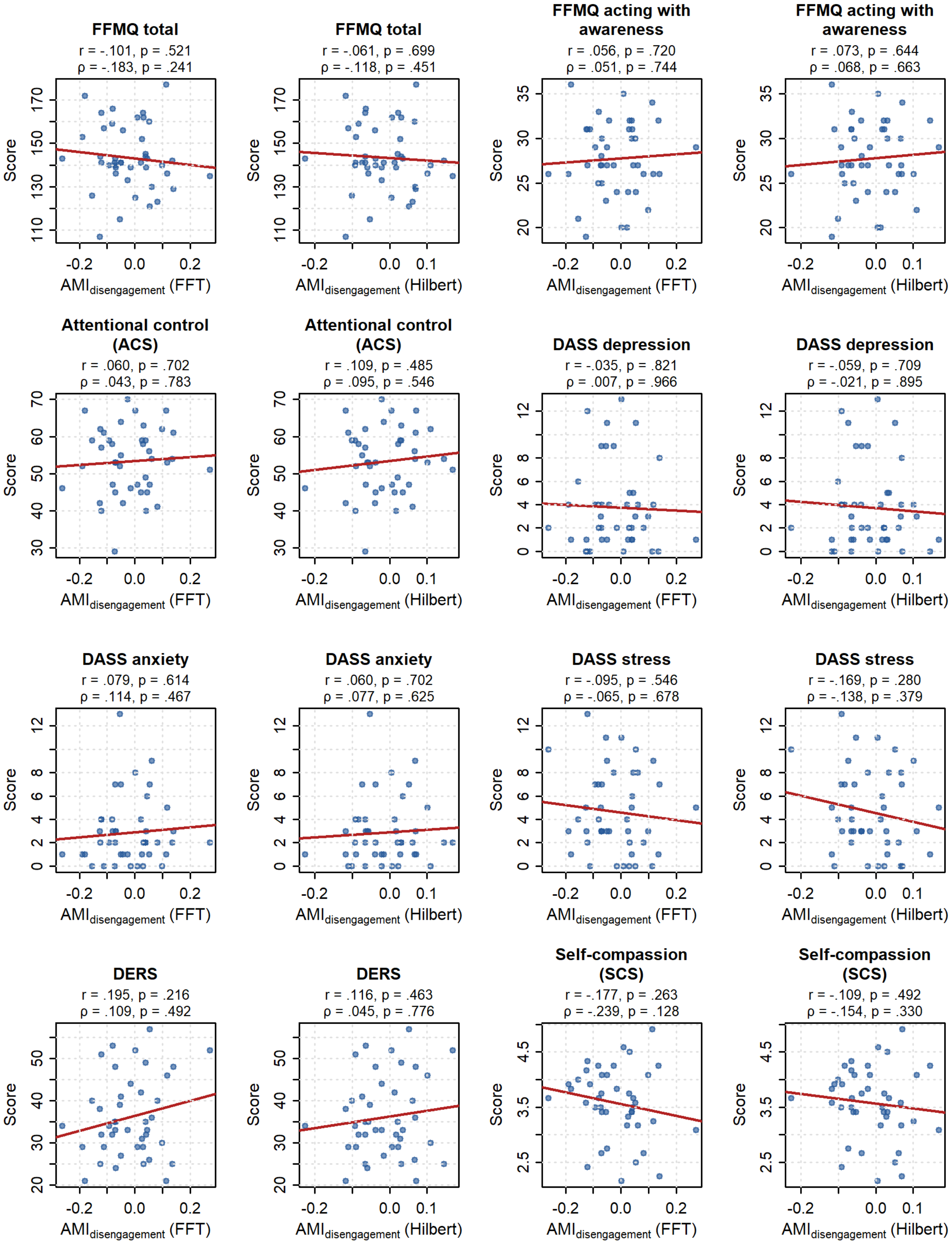


Figure S3. Study 2, $AMI_{disengagement}$ against each self-report measure ($N = 43$; 42 for DERS and self-compassion), as in Figure S1.

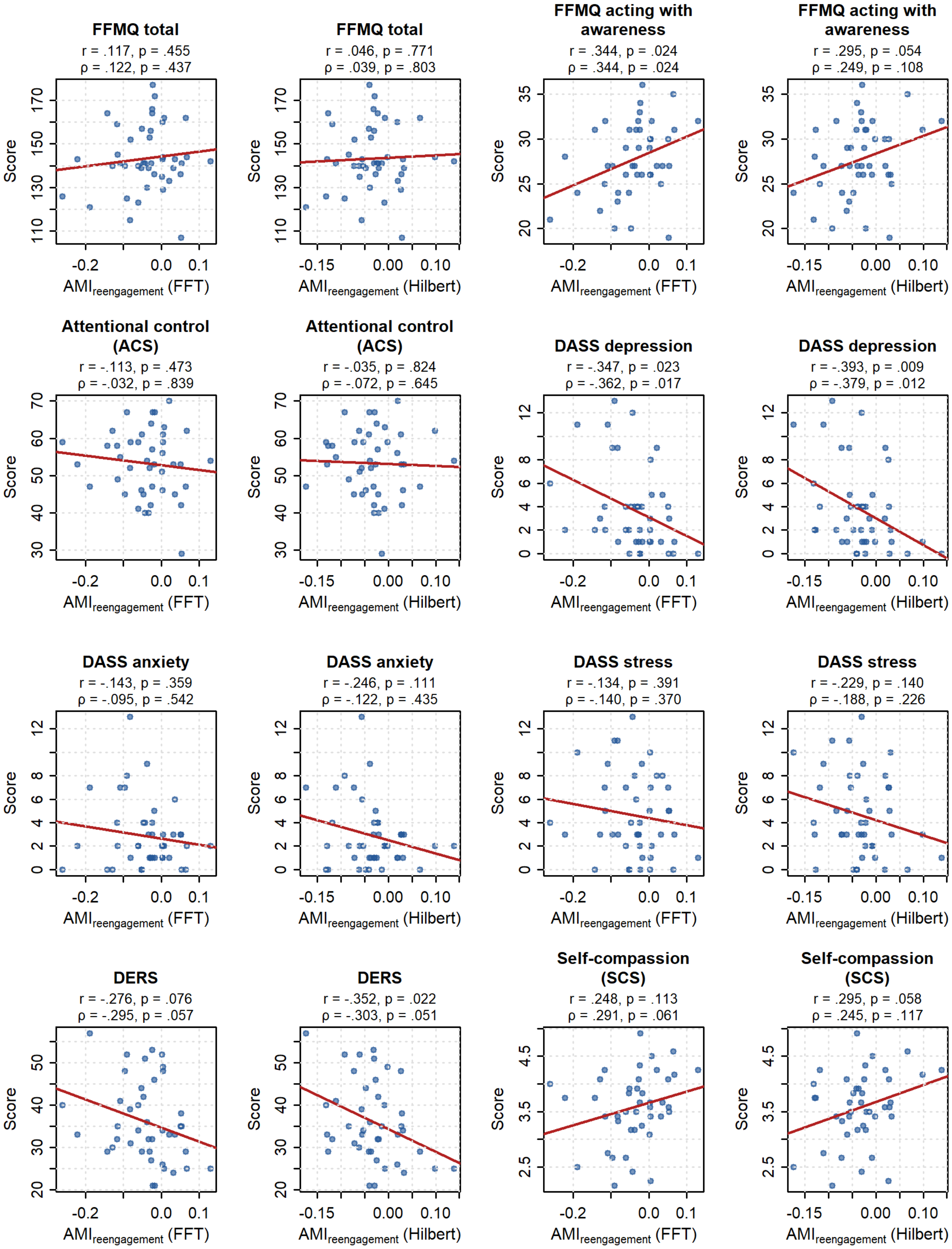


Figure S4. Study 2, $AMI_{reengagement}$ against each self-report measure ($N$ = 43; 42 for DERS and self-compassion), as in Figure S1.

### Supplementary Section S4. Alpha-band control analyses

#### S4.1 Rationale and method.

Tagged responses could in principle be inflated by endogenous alpha-band activity (Gulbinaite et al., 2019; Keitel et al., 2019). Two contamination routes make opposing predictions: direct spectral leakage from the alpha band (8–12 Hz) should affect 15 Hz more than 17.5 Hz, because 15 Hz lies nearer the band, whereas contamination by alpha’s second harmonic should affect 17.5 Hz ($2 \times 8.75$ Hz) more than 15 Hz. From the posterior cluster (O1, Oz, POz, O2, excluding interpolated electrodes) we computed, from identical trials and windows, the ssVEP and endogenous alpha power (8–12 Hz). Ongoing alpha was extracted on the single-trial level and then averaged, because non-phase-locked alpha, unlike the evoked response, cancels under trial averaging; it was taken from a pre-RDK fixation baseline and from both analysis windows. Alpha was correlated across participants with overall ssVEP magnitude, with each modulation index, and with each of the four amplitude values ($A_{\text{engage}}$, $A_{\text{disengage}}$, $A_{\text{ignore}}$, $A_{\text{reengage}}$), separately for each stimulation frequency, and the two frequencies were compared with Williams’s $t$ for dependent overlapping correlations (Steiger, 1980; Williams, 1959).

#### S4.2 Alpha contamination results in Study 1.

Alpha correlated with overall ssVEP magnitude ($r = .54$, $p < .001$, at the posterior electrode cluster; $r = .28$, $p = .02$, on the RESS component), but showed neither contamination signature. The association was statistically indistinguishable at the two stimulation frequencies ($r = .47$ vs $.53$, Williams’s $t$ $p = .56$), ruling out both routes, which predict opposite asymmetries. It was already present for alpha measured before any flickering stimulus appeared (pre-RDK baseline, $r = .53$), was equivalent across all four amplitude values ($r = .46$ to $.56$), and declined monotonically as non-tag-specific variance was removed, from $r = .54$ at the posterior electrode cluster to $r = .28$ on the RESS component and $r = .16$ ($p = .19$) when responses were expressed as signal-to-noise ratios. This pattern indicates between-participant variation in overall signal amplitude rather than spectral overlap. Alpha was unrelated to either modulation index at any electrode set or time window (all $|r| \leq .10$).

#### S4.3 Alpha contamination results in Study 2.

Overall ssVEP magnitude was unrelated to alpha at either stimulation frequency ($r = .07$ at 15 Hz, $r = .13$ at 17.5 Hz, both $p > .39$), and the two frequencies did not differ (Williams’s $t$ $p = .68$). The modulation indices were likewise unrelated to alpha and showed no frequency asymmetry (disengagement $r = .08$ vs $-.07$, $p = .50$; reengagement $r = -.05$ vs $-.07$, $p = .94$).

**Table S6**

*Correlations Between Posterior Alpha and Each of the Four Amplitude Values (Study 2)*

| Alpha window | $A_{engage}$ | $A_{disengage}$ | $\mathbf{A_{ignore}}$ | $A_{reengage}$ |
| --- | --- | --- | --- | --- |
| Baseline | .03 | .08 | **.11** | .06 |
| Pre-switch | .08 | .18 | **.27** | .13 |
| Post-switch | .09 | .17 | **.21** | .12 |
| Change (post − pre) | −.05 | −.14 | **−.26** | −.10 |

*Note.* $N = 48$. Bold: the unattended stimulus before the switch ($A_{ignore}$). No coefficient reached significance (smallest $p = .06$).

No coefficient reached significance in the final sample (smallest $p = .06$, for $A_{ignore}$ in the pre-switch window). The pattern is nonetheless systematic: the two unattended values ($A_{ignore}$, $A_{disengage}$) show the larger coefficients and the two attended values ($A_{engage}$, $A_{reengage}$) sit near zero. This pattern is inconsistent with additive spectral leakage, which would affect cells within the same window equally. Because no coefficient reached significance, we treat this pattern as suggestive rather than established.

#### S4.4 Comparison across studies.

The two studies converge on the finding that matters for the contamination question: neither shows a frequency-specific signature, so neither direct leakage nor harmonic overlap is supported. They differ elsewhere. Study 1 shows a substantial association between alpha and overall ssVEP magnitude that is absent in Study 2, and that behaves as a global between-participant amplitude factor rather than as spectral contamination. Study 2 shows a weak attention-selective pattern, confined to the unattended stimulus, that is absent in Study 1. In neither study was alpha related to the amplitude modulation indices on which all reported associations are based.
